# Repeated phage administration in a mouse model of pneumonia triggers antibody responses against both the phage and its host bacterium

**DOI:** 10.64898/2026.12.02.769169

**Authors:** Solène Ecomard, Quentin Balacheff, Brice Gastineau, Laura Terracol, Céline Mulet, Camille Sivelle, José Bohorquez Garzon, Laurent Debarbieux, Nicolas Dufour

## Abstract

Phage therapy is increasingly used for personalized treatment of antibiotic-resistant infections, yet the immunological consequences of repeated phage administration remain poorly documented. Using a mouse model of pulmonary *Pseudomonas aeruginosa* infection, we show that intrapulmonary administration of a phage preparation induces dose-dependent neutralizing antibodies that cross-react with closely related but not with phylogenetically distant phages. Unexpectedly, phage immunization alone conferred complete protection against lethal pulmonary *P. aeruginosa* infection, in the absence of any prior bacterial exposure. This protection correlated with antibodies directed against *P. aeruginosa* outer membrane components, indicating that residual bacterial antigens in purified phage preparations can elicit a functional adaptive immune response against the pathogen. Our findings provide a mechanistic hypothesis for the controversial immunomodulatory role of phages, propose an explanation for why anti-phage neutralizing antibodies do not systematically compromise therapeutic efficacy, and raise the provocative question of whether ever-purer phage preparations are truly desirable.

## INTRODUCTION

Phage therapy is a promising solution for difficult-to-treat infections, including those caused by antibiotic-resistant bacteria, as supported by accumulating compassionate-use treatments, which are growing with the worldwide spread of antimicrobial resistance [1, 2]. Nevertheless, several challenges and unknowns remain, one of which is the host immune response directed against phages.

Phage therapy consists of introducing a prokaryotic virus into a host suffering from an infection caused by a susceptible bacterium. However, phages are nothing more than foreign protein-based structures to the human host, which can mount an adaptive immune response against them. Such a response may become problematic during repeated or prolonged administrations, since neutralizing antibodies could compromise treatment efficacy [3]. This is particularly relevant for cystic fibrosis patients colonized by respiratory pathogens such as *Pseudomonas aeruginosa* and experience recurrent infectious episodes, or for immunocompromised patients infected with non-tuberculous mycobacteria, which require long-term treatment [4–6].

Immune responses to phages in humans were reported more than sixty years ago, outside the field of phage therapy. Bacteriophage φX174 — a historical pillar of molecular biology — was used primarily to monitor the ability of immunocompromised patients to mount an adaptive immune response after intravenous administration [7, 8], and this “diagnostic tool” has proved reliable in a wide range of immunodeficiency settings [9–11]. More recently, additional evidence of anti-phage immune responses has emerged in the context of phage therapy [2, 6, 12–14], mainly following intravenous administration but also nebulization [15]. However, it remains unclear whether anti-phage antibodies elicited by phage therapy compromise therapeutic outcomes in the context of lung infection.

Using a mouse model of acute *P. aeruginosa* pneumonia, we investigated whether repeated pulmonary administration of phages (two doses tested), with and without concomitant lung infection, can induce immunization against phage (IAP), with production of anti-phage antibodies (AP-Abs). Three weeks after this immunization step, we assessed the neutralizing capacity of AP-Abs, their impact on phage therapy efficacy during a second infection treated with the same phage, and their cross-reactivity against different phages. We show that pulmonary administration elicits AP-Abs that neutralize the phage and, unexpectedly, its host bacterium, which raises questions about phage purification and phage therapy efficacy determinants.

## RESULTS

### Rationale of the study and experimental design

To investigate whether anti-phage antibodies elicited during a first course of phage therapy could compromise the efficacy of a second course, we designed a protocol involving two consecutive episodes of pneumonia in mice, three weeks apart. We needed a single phage capable of infecting two *P. aeruginosa* strains (PAK and CHA), used to generate the two infections. These two well-characterized clinical isolates [16, 17] were selected as we previously showed they were suitable to induce pneumonia in mice [18]. We used the *Pakpunavirus* phage PAK_P4, known to rescue PAK-infected mice [18, 19], with an efficiency of plaquing (EOP) of 1 and 0.01 on strains PAK and CHA, respectively. To increase its efficacy towards CHA, we adapted PAK_P4 *in vitro* by serial passage in broth on this strain (see Methods), isolating a variant with an EOP of 1 on both strains, named PAK_P4_CHA.

Next, we checked whether antibodies raised in rabbits against strain PAK also recognize strain CHA, to detect cross-immunization that would jeopardize our design. This was indeed the case, as previously reported for other *P. aeruginosa* strains, likely because of shared antigenic motifs [20–22].

We therefore revised our design (**Figure 1**, **Table S1**), since a first *P. aeruginosa* infection would have induced antibacterial immunity liable to alter the outcome of the second challenge (e.g., reduced lethality). We replaced *P. aeruginosa* in the first infection with *Escherichia coli*. The first, non-lethal infection used *E. coli* strain 536, known to cause pneumonia in mice [23]; the second, lethal infection used *P. aeruginosa* strain CHA. The sub-lethal first inoculum ensured animal survival until the second challenge, whereas the lethal second inoculum provided a clear, binary readout of treatment efficacy. We used bioluminescent variants of these strains (CHA*_lumi_* and 536*_lux_*) [18, 23], allowing recording of emitted light in the chest area of live animals, directly related to lung bacterial loads.

**Figure 1.**
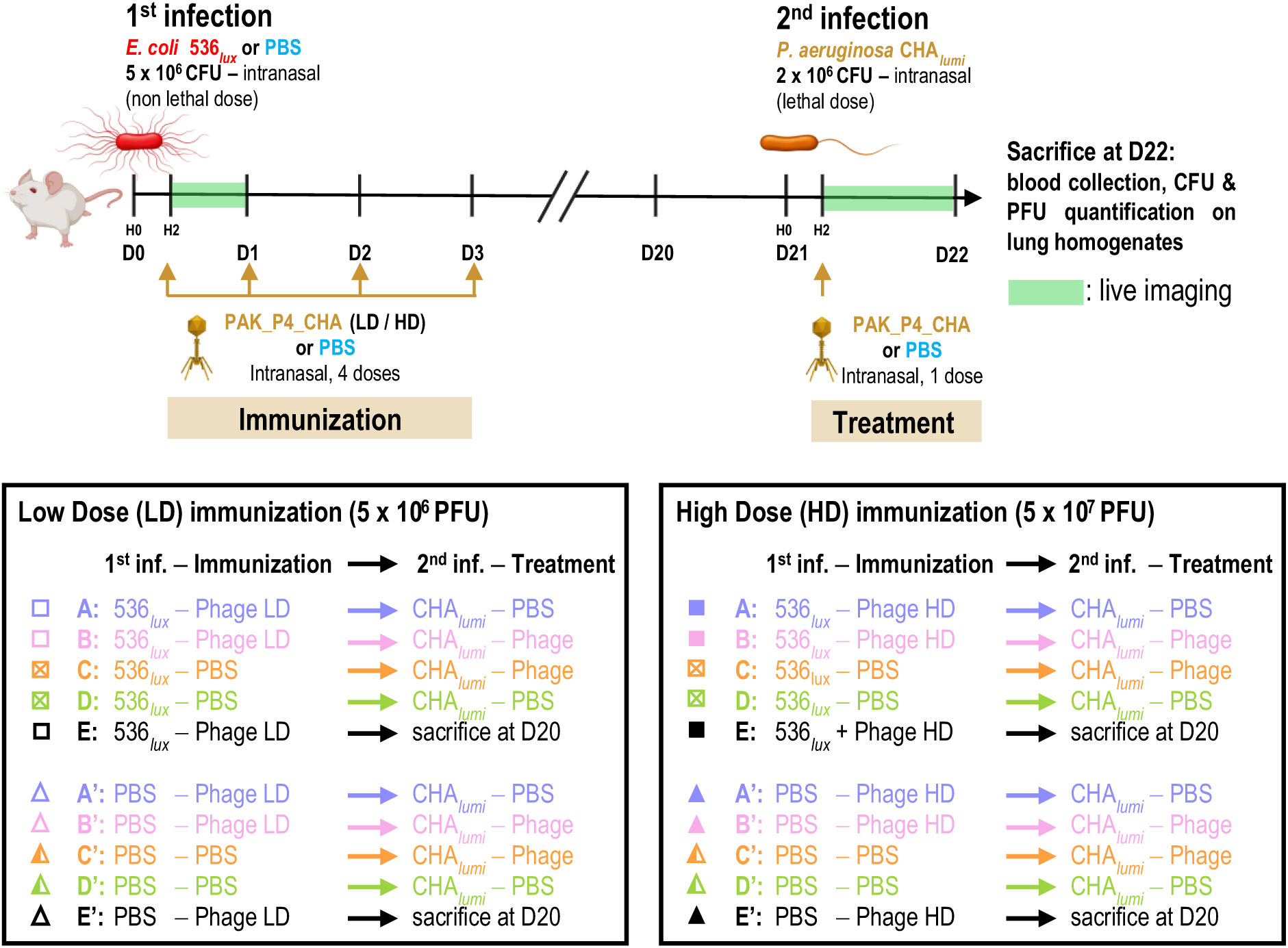
Experimental design and group composition for evaluating anti-phage immunization during pulmonary phage therapy. Two successive episodes of lung infection were induced: the first on D0, using a non-lethal dose of *E. coli* 536*_lux_* (groups A–E) or PBS (mock infection, groups A’–E’); and the second on D21, using a lethal dose of *P. aeruginosa* CHA*_lumi_* (all groups except E and E’, which were sacrificed on D20). Phage PAK_P4_CHA is unable to infect *E. coli* and specifically targets *P. aeruginosa*. Immunization consisted of four daily administrations of phage PAK_P4_CHA at one of two dose levels (see below). Phage treatment consisted of a single administration of PAK_P4_CHA (5 × 10⁶ PFU/mouse). Groups are color-coded according to the immunization received (phage PAK_P4_CHA or PBS) and the treatment administered (phage or PBS). An additional distinction indicates the two independent experimental sets corresponding to the two immunization doses: low dose (LD, left panel, open symbols) and high dose (HD, right panel, filled symbols).

The immunization step (Day 0 to 3) consisted of repeated intranasal administration of purified PAK_P4_CHA (TFF-based purification, **see Methods**), starting 2 h after the first infection (four administrations, once daily). Two doses of the same phage suspension were tested (low: 5×10⁶ PFU; high: 5×10⁷ PFU) to detect a possible dose–response relationship in the anti-phage antibody response. Three weeks later (Day 21), mice were challenged with CHA*_lumi_*, and phage therapy was initiated 2 h post-infection with the same phage (5×10⁶ PFU). Importantly, PAK_P4_CHA is not active against *E. coli* 536*_lux_*.

Appropriate control groups were included (**Figure 1**, **Table S1**): during immunization, PBS was administered instead of 536*_lux_* (mock-infection) or instead of PAK_P4_CHA (mock-immunization); during therapy at Day 21 (second infection), PBS was used instead of PAK_P4_CHA (mock-treatment). Groups comprised at least ten animals (**Table S1**). Comparison of data across these groups (luminescence, CFU and PFU quantification, body weight, presence of AP-Abs, neutralization assay) was anticipated to address the consequences of a potential immune response against phages during pulmonary phage therapy.

### A first sub-lethal pneumonia by *E. coli* does not affect the fatal outcome of a second infection by *P. aeruginosa*

To validate a key prerequisite for unbiased analysis — the absence of cross-immunization between the two bacterial strains — we analyzed groups D and D’. These differed only by the presence (D) or absence (D’) of the initial 536*_lux_* infection; all animals were mock-immunized with PBS and subjected to the second CHA*_lumi_* challenge without phage treatment.

Following the second infection, all animals developed a lethal pulmonary infection with increasing lung bacterial load over time (bioluminescence recordings and CFU counts; **Figure 2**) and reached humane endpoints 20 h post-infection (p.i.), as previously reported for acute *P. aeruginosa* infection [18, 24]. No difference was observed between groups D and D’, either in lung CFU counts (median: 5.4×10⁸ vs. 8.3×10⁸ CFU/g, p=0.45, Mann-Whitney) or in emitted light at 20 h p.i. (median: 8.9×10⁴ vs. 9.6×10⁴ photons/sec/cm²/sr, p=0.71, Mann-Whitney).

**Figure 2.**
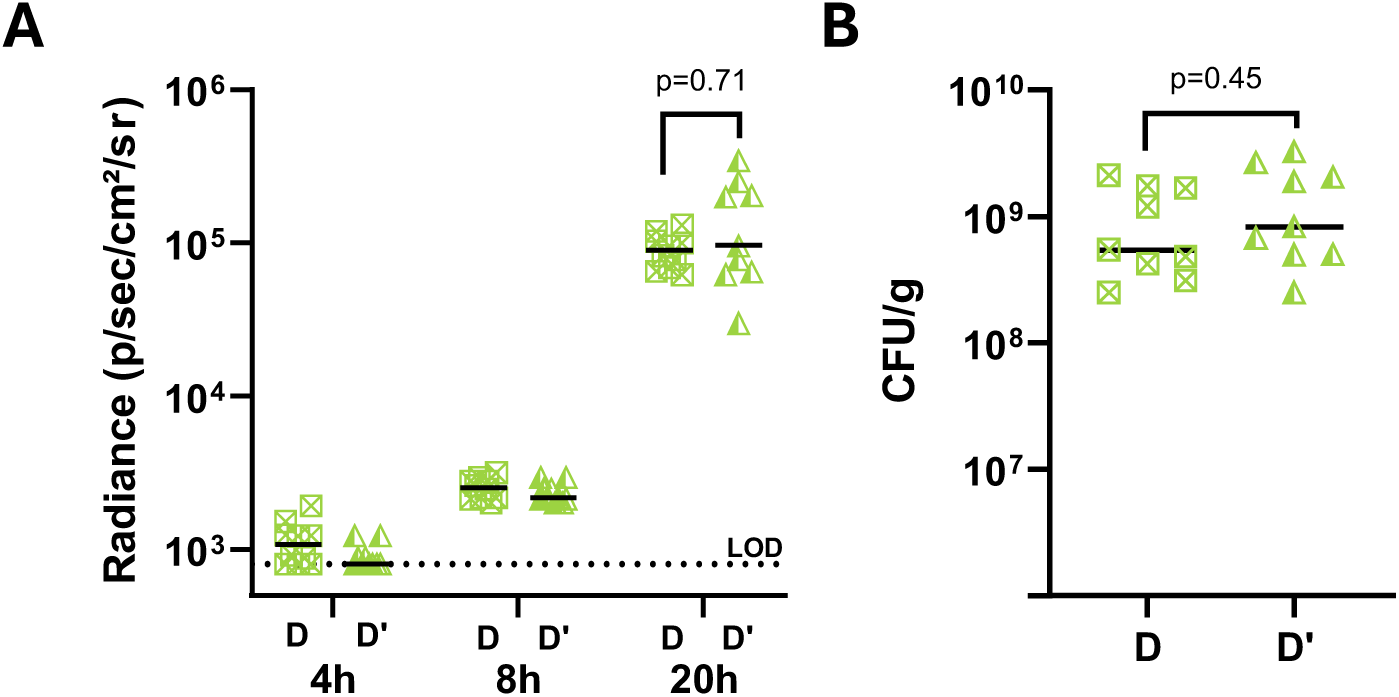
Evolution of the bioluminescence signal recorded in the lung area (left) and CFU quantification (right) in lung homogenates, in non-immunized and non-treated animals, after the second infection with strain CHA*_lumi_*. Group D corresponds to animals that have been infected with strain 536*_lux_* during the first infection, and group D’ to mock-infected animals (PBS). Data represented correspond to individual values and medians. LOD: limit of detection, set at 800 p/sec/cm²/sr. Indicated p-value: Mann-Whitney test.

Thus, the initial *E. coli* infection did not trigger cross-immunization capable of modifying the course of the subsequent *P. aeruginosa* infection.

### Phage therapy efficacy against *P. aeruginosa* infection is not affected by a prior infection with *E. coli*

We next evaluated PAK_P4_CHA treatment at D21 (single intranasal dose, 2 h p.i.) in CHA-infected, mock-immunized animals following a first infection by either *E. coli* (group C) or PBS (group C’). In both groups, phage treatment prevented the rise of emitted light over time (**Figure 3**), whereas endpoint CFU loads were among the lowest observed (**Figure 4**). Accordingly, median PAK_P4_CHA titer in lung homogenates reached 2.5×10⁸ PFU/g at endpoint for groups C+C’, the highest values observed (**Figure 5**). This corresponded to a ≈7-fold amplification at 24 h p.i. (given a mean lung weight of 0.374 g) relative to the treatment dose (5×10⁶ PFU).

**Figure 3.**
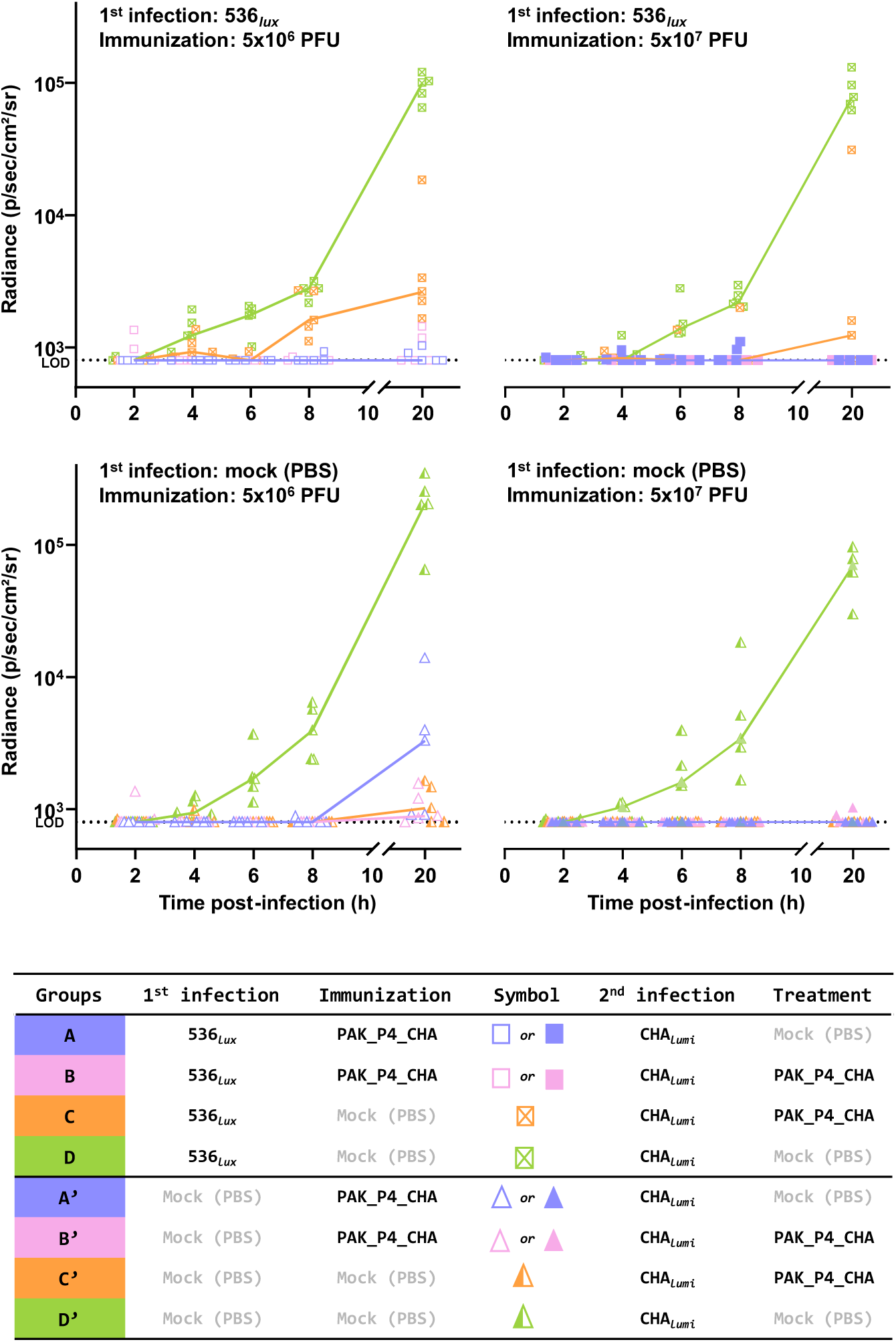
Bioluminescence signal recorded in the lung area over time after the second infection with strain CHA*_lumi_*. Data from animals infected during the first challenge with *E. coli* 536*_lux_* (groups A, B, C and D) are displayed in the upper panel, while mock-infected animals receiving PBS (groups A’, B’, C’, and D’) are displayed in the lower part. Graphs on the left side correspond to animals immunized with the low dose of phage (5×10^6^ PFU) and graphs on the right correspond to those immunized with the high dose (5×10^7^ PFU). As described in the table, colors identify the main animal groups: purple corresponds to group A and A’ (immunized, not treated), pink to group B and B’ (immunized, treated), orange to group C and C’ (not immunized, treated) and green to group D and D’ (not immunized, not treated). Each graph shows individual values of radiance over time (5 mice per group, symbols); the line represents the median value for each group. LOD: limit of detection, set at 800 p/sec/cm²/sr.

**Figure 4.**
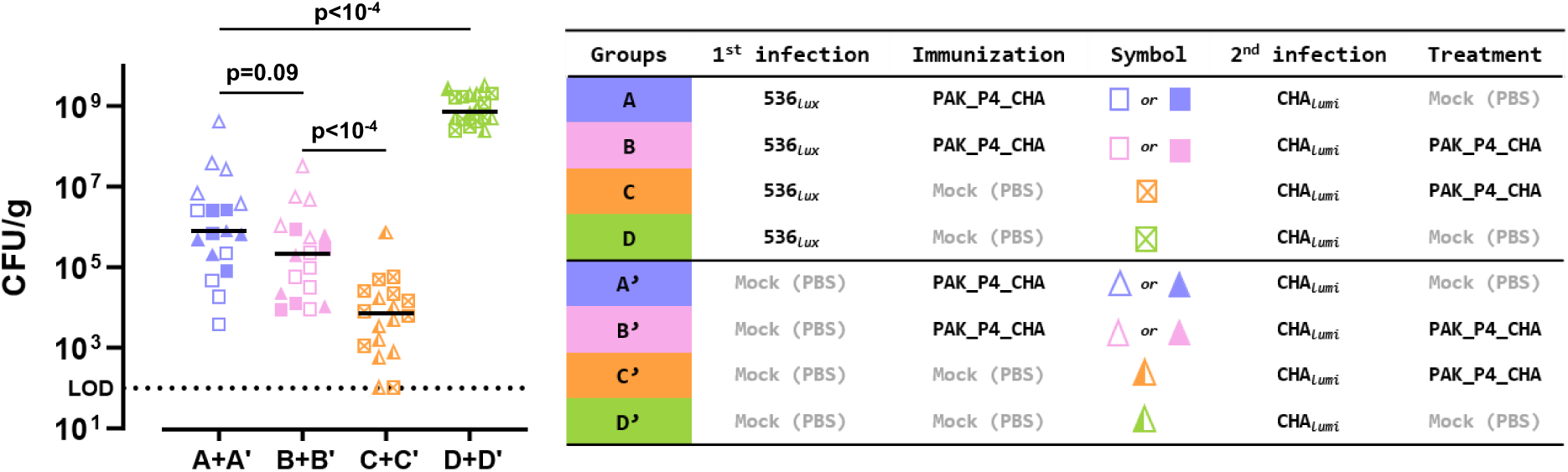
CFU counts of CHA*_lumi_* (individual values and median) in lung homogenates of mice 24 hours after the second challenge. All independent experiments are merged in this graph. As described in the table, colors identify the main animal groups: purple corresponds to group A and A’ (immunized, not treated), pink to group B and B’ (immunized, treated), orange to group C and C’ (not immunized, treated) and green to group D and D’ (not immunized, not treated). Indicated p value: Mann-Whitney test.

**Figure 5.**
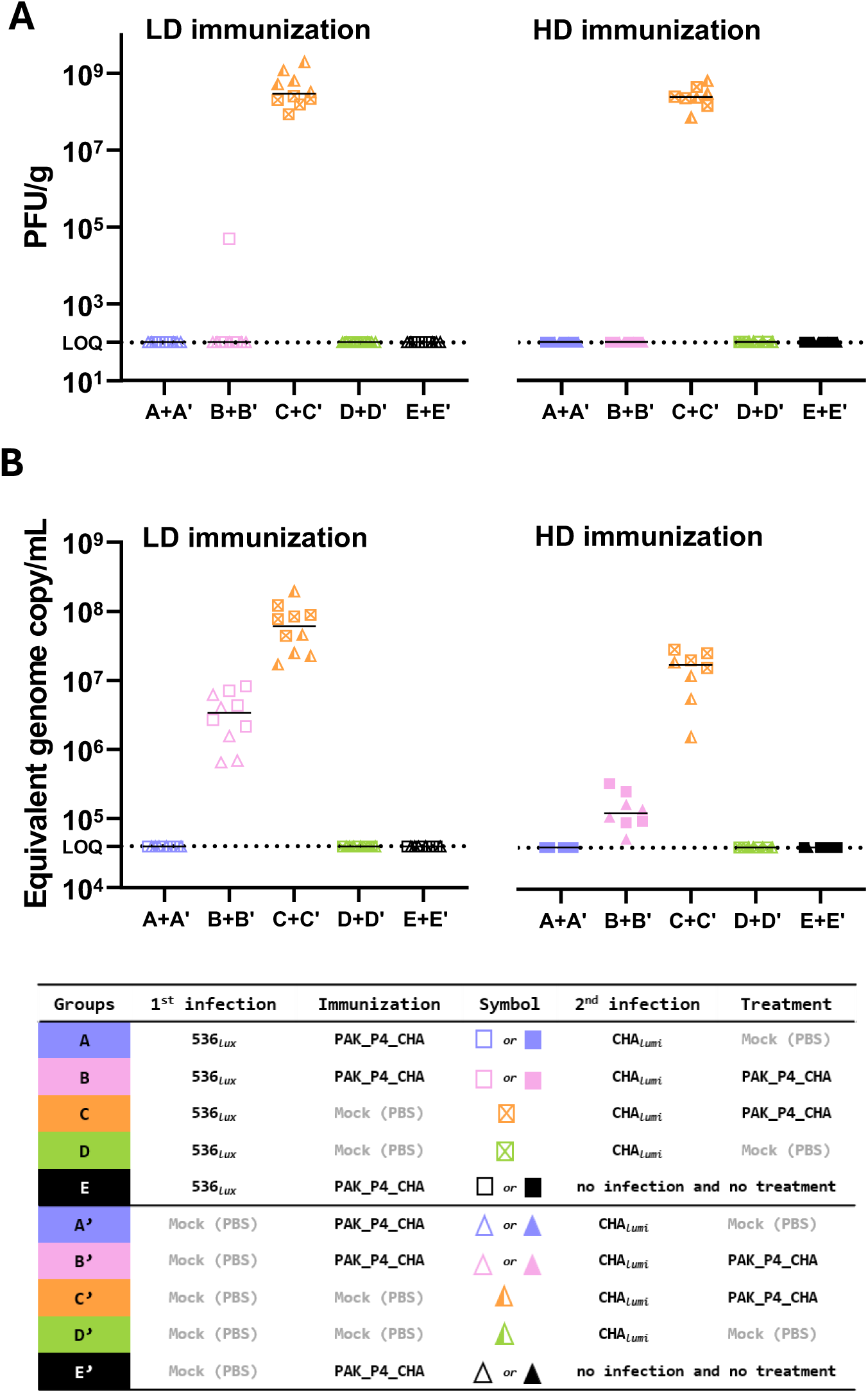
Quantification of phage in the lungs of animals 24 hours following the second infection. Two different methods were used: plaque assay (**A**) or qPCR (**B**). Data represent individual values with medians and are sorted according to phage immunization dose (LD: 5×10^6^ PFU and HD: 5×10^7^ PFU). As described in the table, colors identify the main animal groups: purple corresponds to group A and A’ (immunized, not treated), pink to group B and B’ (immunized, treated), orange to group C and C’ (not immunized, treated), green to group D and D’ (not immunized, not treated), and E to group E and E’ (immunized but sacrificed just before the second infection). LOQ: limit of quantification set to 100 PFU/g for plaque assay and 40,000 equivalent genome copy/mL for qPCR.

No significant difference in CFU or PFU counts was observed between groups C and C’. The bioluminescence signal at 20 h p.i. was significantly lower in C’ than in C (median: 1.9×10⁴ vs. 0.8×10⁴ photons/sec/cm²/sr, p=0.006, Mann-Whitney), but the biological relevance of this small difference (<0.4 Log₁₀) remains uncertain.

We concluded that prior *E. coli* infection did not compromise phage therapy efficacy against a *P. aeruginosa* infection initiated 3 weeks later.

### Phage-immunized animals control *P. aeruginosa* infection in the absence of treatment

Having shown that the first *E. coli* infection affects neither the outcome of the second infection nor its treatment, we asked whether phage immunization (Day 0 to 3, low or high dose) during a first infection by *E. coli* (group A) or PBS (group A’) would do so.

Surprisingly, bioluminescence showed no rapid increase in radiance over time in groups A and A’ (**Figure 3**). Endpoint CFU loads were about 3-log lower than in groups D and D’ (median: 7.8×10⁵ vs. 7.4×10⁸ CFU/g; p<0.0001, Mann-Whitney; **Figure 4**), confirming that infection was being resolved. This control was not caused by residual phages from the immunization step performed three weeks earlier, since no phages were detected in lung homogenates by plaque assay or qPCR (**Figure 5**), in agreement with previously reported pulmonary half-life estimates (t½ ≈ 8-10 h) [25, 26].

Animals in groups A and A’ exhibited infection-control profiles comparable to those of immunized and phage-treated groups (B and B’), as assessed by CFU counts and bioluminescence (**Figures 3 and 4**).

We concluded that immunization by the phage preparation, with or without a concomitant first sub-lethal *E. coli* infection, protected animals from a lethal *P. aeruginosa* infection initiated 3 weeks later. This unexpected conclusion prompted several questions, addressed below using complementary approaches.

### Repeated administration of the phage preparation elicited anti-phage antibodies (AP-Abs), with neutralizing IgG

We next tested the hypothesis that repeated intranasal phage administration induces an anti-phage adaptive immune response, assessing anti-phage IgG in mouse serum by ELISA. Antibody reactivity was measured by the half-maximal effective concentration (EC_50_), defined as the serum dilution yielding 50% of the maximal absorbance signal.

All animals that received PAK_P4_CHA from Day 0 to Day 3 (groups A, A’, B, B’, E, E’) developed an adaptive response, as shown by anti-phage IgG. The level of immunization was comparable to that of the positive controls (**Figure 6**), consisting of commercially purified polyclonal IgG from guinea pigs immunized against PAK_P4 (custom production, Covalab, France). In non-immunized animals (groups C, C’, D, D’), only a non-specific background signal was detected, comparable to that of healthy, unmanipulated mice (**Figures 6 and S1**).

**Figure 6.**
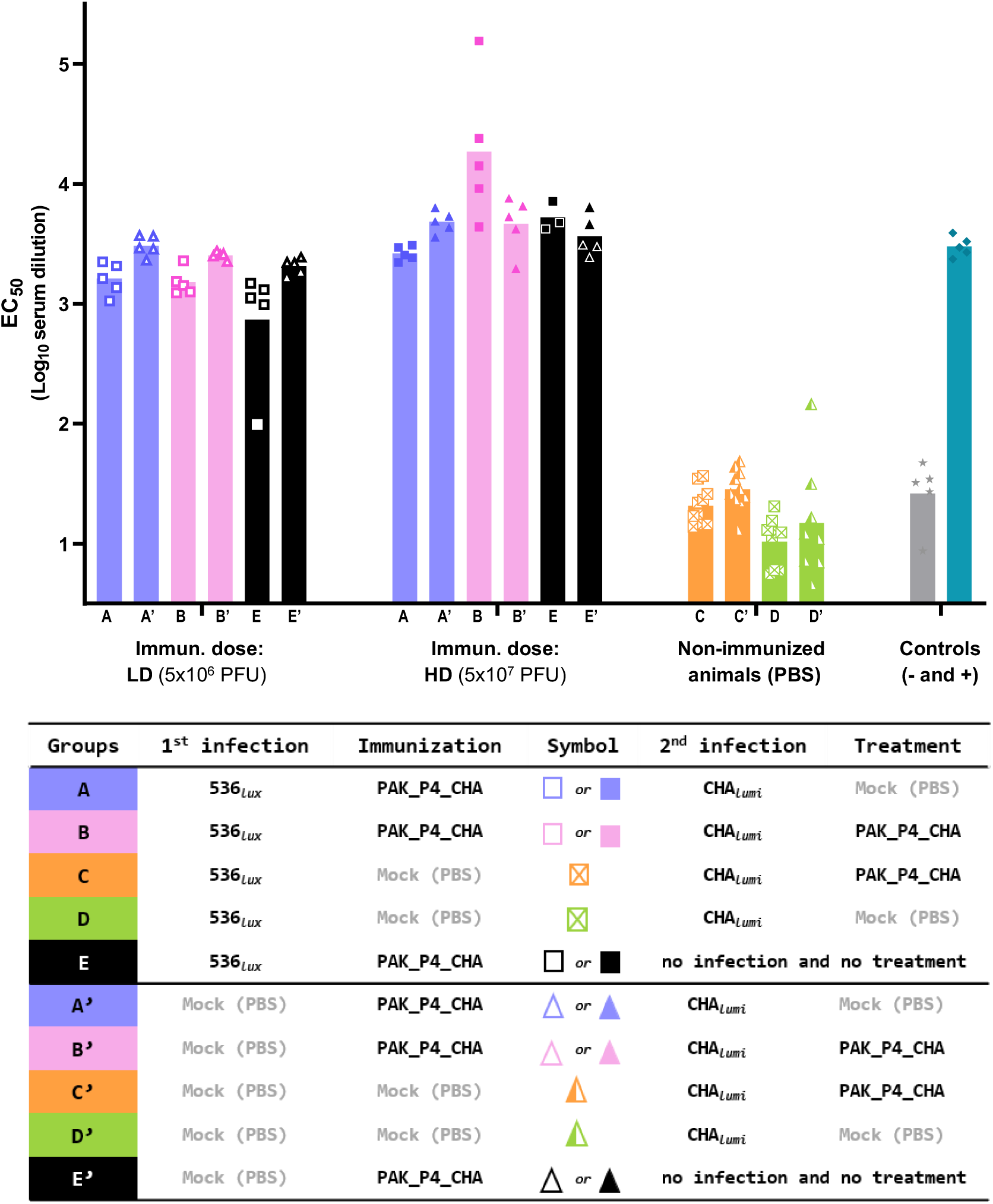
Mean and individual EC_50_ values of serum IgG anti-PAK_P4_CHA obtained by ELISA. An indirect ELISA was performed using purified phage PAK_P4_CHA as the coating antigen, mouse sera as the source of anti-phage primary antibodies, and an HRP-conjugated anti-mouse IgG antibody as the secondary antibody. Data are clustered according to phage immunization dose (LD, 5×10^6^ PFU or HD, 5×10^7^ PFU) and group (color-coded, symbols). Non-immunized animals received PBS instead of phage (group C+C’ in orange, D+D’ in green). The negative control (grey bar) corresponds to serum from healthy unmanipulated mice. The positive control (turquoise bar) corresponds to the EC_50_ obtained from purified polyclonal IgG from guinea pigs immunized with phage PAK_P4.

Comparing the two immunization doses (LD: 5×10⁶ PFU; HD: 5×10⁷ PFU), EC50 values were significantly higher after HD immunization, irrespective of concomitant *E. coli* infection or mock-infection (Figure S2, p<0.0001, mixed-effects analysis). Moreover, after LD exposure, EC50 values were significantly higher in the absence of concomitant infection (groups A’, B’, E’) than in infected animals (groups A, B, E; p<0.02 for each grouped comparison, Mann-Whitney; **Figure S2**). This difference disappeared after HD immunization, suggesting a plateau effect.

We next investigated whether these AP-Abs could block the interaction between PAK_P4_CHA and CHA*_lumi_*. Whereas sera from non-immunized animals (groups C, D, C’, D’) showed no detectable neutralizing activity at Day 22, sera from animals that had developed AP-Abs (groups A, A’, B, B’, E, E’) neutralized phage particles (**Figure S3**). Neutralization titers (NT_50_, the reciprocal of the serum dilution producing a 50% reduction in viral infectivity relative to virus-only controls) were below 100, and neutralizing activity was lost beyond a 1:315 dilution (2.5 log₁₀), even in the most strongly immunized animals (**Figure S3**). Consistent with the dose-response relationship for EC_50_ values, the highest NT_50_ values were obtained after high-dose immunization (**Figure S3**).

The instantaneous neutralizing capacity of an organism is not infinite: the antigen load (in therapy, the number of phage particles administered) could exceed the binding capacity of pre-existing phage-specific antibodies, at least for the time needed to replenish them. Knowing (a) the number of phage particles in the neutralization assay, (b) the highest serum dilution at which complete neutralization was observed, (c) mouse body weight, and (d) total blood volume and haematocrit, we approximated the total neutralizing capacity of a single animal in a worst-case scenario (i.e., the highest level of immunization; see **Supplementary Material**). We estimated that the serum of a single animal could neutralize 2.6×10⁷ phage particles, a fivefold higher amount than the therapeutic dose administered in our model.

### Anti-phage antibodies neutralized only closely related phages

To determine the extent to which neutralizing antibodies raised by immunization could target other phages, sera from immunized mice were tested against three other phages: PAK_P2, CHA_P1 and LUZ19v.

PAK_P2 and CHA_P1 [18], two myoviruses, both belong to the family *Vandenendeviridae* but to different genera: PAK_P2 is a *Pakpunavirus*, like PAK_P4_CHA, whereas CHA_P1 is a *Nankokuvirus*. In contrast, the podovirus LUZ19v [27] is more distantly related and belongs to the genus *Phikmvvirus*, family *Autoscriptoviridae* (**Table S2**, **Figure S4**).

Since the major capsid protein (MCP) likely carries the main exposed phage antigens [28–30], we compared MCP amino acid sequences: PAK_P2 and PAK_P4_CHA MCPs shared 100% identity, whereas CHA_P1 and LUZ19v MCPs shared only 46.9% and 35% identity with PAK_P4_CHA, respectively (**Figure S5**). Remarkably, neutralization assays revealed cross-reactivity of sera from PAK_P4_CHA-immunized animals against PAK_P2 (comparable neutralization) and CHA_P1 (weaker neutralization), but no reactivity against LUZ19v (**Figure S6**). These results support the role of the MCP as a major antigenic determinant and highlight the risk of cross-neutralization when antigenically related viruses are used in therapy.

### Adaptive immune response compromises PFU quantification accuracy by plaque assay

Analyzing viral load in lung homogenates of phage-treated animals (groups B+B’ and C+C’), we observed a marked difference between these pooled groups. At sacrifice, no phage could be detected by plaque assay in the lungs of phage-immunized animals (B+B’), despite intrapulmonary phage administration the day before (**Figure 5, Panel A**). By contrast, non-immunized animals (C+C’) displayed the expected titers (≈10⁸ PFU/g), consistent with phage administration 24 h earlier and amplification on CHA*_lumi_*.

Having demonstrated the neutralizing capability of sera from immunized mice, we hypothesized that plaque assays on lung homogenates were negatively impacted by AP-Abs, invalidating the method. An alternative quantification by qPCR showed that phages were indeed present in immunized animals (B+B’; **Figure 5, Panel B**), validating this hypothesis.

### Anti-phage immunity limits phage amplification, but its consequences for bacterial control remain unresolved

Although the same treatment dose was administered to all treated groups, phage concentrations quantified by qPCR in lungs of phage-immunized animals (B+B’) were significantly lower than in non-immunized animals (C+C’): 7.2×10⁵ vs. 2.8×10⁷ genome copy equivalents/mL, p<0.0001, Welch’s test (**Figure 5**).

This could reflect reduced *in vivo* phage amplification on CHA*_lumi_* due to neutralizing AP-Abs in groups B and B’. Although supported by higher CFU counts in lung homogenates of groups B+B’ than C+C’ (2.1×10⁵ vs. 6.9×10³ CFU/g, p<0.0001, Mann-Whitney, **Figure 4**), the bioluminescence signal (reflecting metabolically active bacteria at acquisition, **Figure 3**) showed the opposite trend with very low radiance: median radiance tended to be lower in immunized animals (B+B’: 800 [800, 994] p/sec/cm²/sr) than in non-immunized animals (C+C’: 1129 [800, 2088] p/s/cm²/sr, p=0.05, Mann-Whitney).

This discrepancy may arise because lung homogenization brings alveolar phages into contact with antibodies present in blood and capillaries, enhancing neutralization *in vitro* and thus artefactually increasing countable bacteria. Moreover, concomitant immunization against the bacterium was an additional confounding factor preventing definitive conclusions (see below).

### Repeated administration of the phage preparation induces co-immunization against CHA*_lumi_*, the bacterial host used to produce this phage

Because phage-immunized animals in groups A+A’ survived a lethal CHA*_lumi_* infection despite the absence of treatment, and because the only difference between groups A+A’ and D+D’ was the phage immunization step, we hypothesized that repeated phage administration had immunized the animals against strain CHA*_lumi_*.

We tested this using two complementary approaches. First, mouse sera were screened for IgG targeting CHA*_lumi_* by immunofluorescence microscopy: the signal was positive only with sera from animals that had received repeated phage administration (groups A, A′, B, B′, E, E′), with clear peripheral labelling of the bacterial envelope. No staining was observed with sera from animals that did not receive the phage preparation (groups C, C′, D, D′; **Figure 7**).

**Figure 7.**
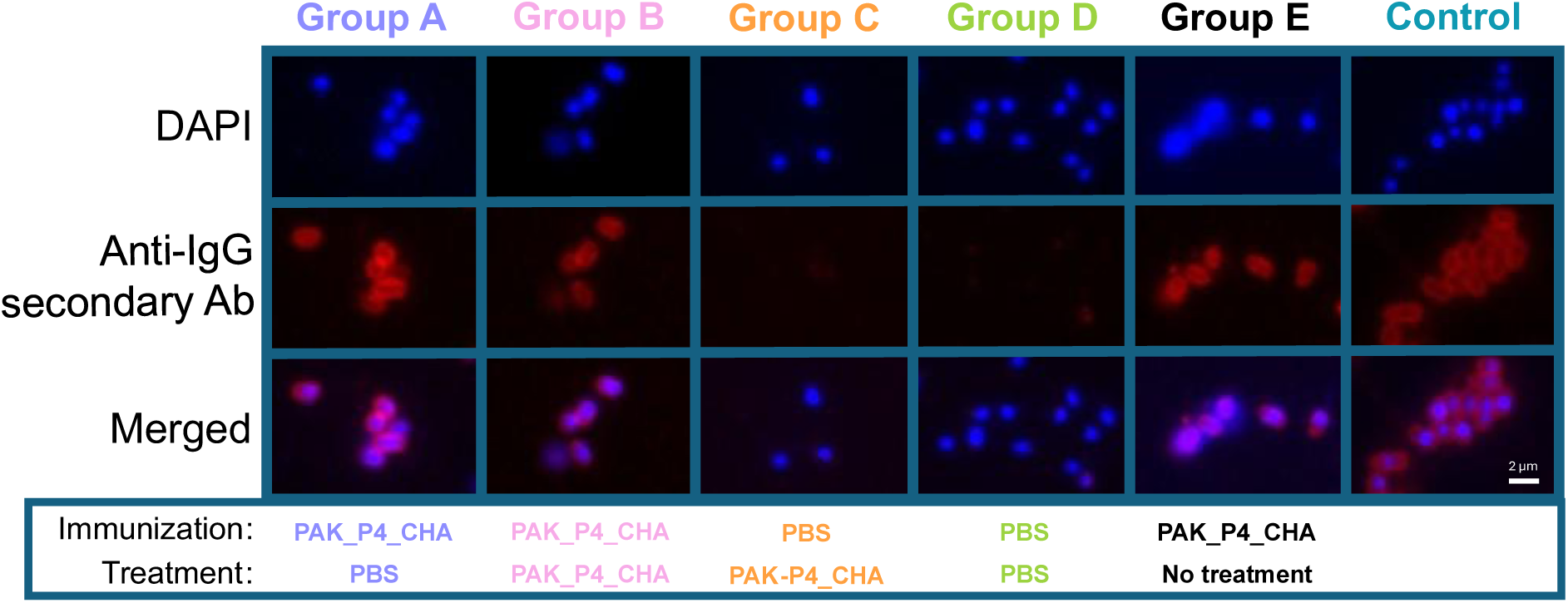
Immunofluorescence microscopy of strain CHA*_lumi_* after incubation with serum from mice immunized with the low dose phage preparation (group A, B, E) or with PBS (group C, D). The presence of IgG targeting outer membrane proteins of the strain was detected using a fluorochrome-coupled secondary antibody. The positive control (last column on the right) corresponds to strain CHA*_lumi_* incubated with polyclonal purified IgG (see Methods). Identical results were obtained with groups A’, B’, E’ (low dose immunization) and C’, D’ but are not displayed. Images were recorded with a 100x objective.

Second, these results were confirmed by a dedicated indirect ELISA (antigen coating with outer membrane protein extract from CHA*_lumi_*; mouse sera as primary antibodies; HRP-conjugated anti-mouse IgG as secondary antibody). IgG against CHA*_lumi_* outer membrane proteins were present only in sera of animals that had repeatedly received the phage preparation (**Figure S7**).

Thus, all animals exposed to repeated administration of the PAK_P4_CHA preparation developed antibodies against CHA*_lumi_* in addition to AP-Abs, without any prior exposure to this strain. As IgG targeting CHA*_lumi_* could not have appeared only 24 h after infection, and because this anti-*P. aeruginosa* immunization was also present in animals never exposed to CHA*_lumi_* (groups E and E’, sacrificed before the second challenge), we concluded that the phage preparation had promoted this anti-CHA*_lumi_* antibody response.

### Endotoxin content of the phage preparation had a significant impact on animal body weight during immunization

Although the same phage preparation batch was used throughout, animals received different amounts of endotoxin according to the immunization dose. Our stock suspension lost approximately 2.5 log₁₀ in phage titer over six months, whereas the endotoxin concentration remained unchanged owing to its intrinsic stability. Unfortunately, the resulting increase in the endotoxin-to-phage ratio was appreciated only retrospectively, on recalculation of the administered doses. Because less dilution was required to reach the target phage dose, the animals received a higher endotoxin load than initially intended. Mice immunized with the LD received 27 endotoxin units (EU) per administration, whereas HD mice received 13,600 EU.

This high endotoxin dose significantly impacted morbidity during immunization: body weight monitoring **(Figure S8**) after the initial infection demonstrated significantly greater weight loss at day 3 p.i. in animals receiving the HD, regardless of concomitant 536*_lux_* infection (**Figure S9**). A rapid recovery followed.

## DISCUSSION AND CONCLUSIONS

Our main objectives were to investigate whether repeated intrapulmonary administration of a phage during lung infection could induce an adaptive immune response against the phage, and to assess the impact of the resulting anti-phage antibodies on phage therapy efficacy during a subsequent infection.

Our main findings are as follows:

- Four phage administrations into the lung were sufficient to trigger an efficient adaptive anti-viral response, evidenced by phage-specific neutralizing IgG. These AP-Abs also neutralized antigenically related phages — including a phage from a different genus — and compromised the reliability of PFU counting by plaque assay.
- Repeated phage administration caused an unexpected co-immunization against the *P. aeruginosa* strain, supported by IgG targeting outer membrane proteins of CHA*_lumi_* and by the survival of immunized, mock-treated animals challenged with a lethal dose of this strain, which was used to produce the phage preparation.
- When evaluating the impact of anti-phage immunization on phage therapy efficacy, we observed an increased bacterial load in lung homogenates and decreased phage amplification compared with non-immune animals. Both observations argue for reduced efficacy of phage therapy in the presence of anti-phage immunization. However, no firm conclusion can be drawn, owing to the confounding effect of the phage preparation on bacterial control (i.e. immunization against the *P. aeruginosa* strain).

Crucially, this antibacterial immune response could only be evidenced because our experimental design incorporated two essential features: (i) a follow-up period sufficient to allow the development of an adaptive humoral response, and (ii) an untreated control group. These findings raise important questions for phage therapy.

**First**, our results question the purity of the phage preparation and can only be explained by residual bacterial antigens in the administered material. We used a standard purification procedure based on tangential flow filtration (TFF) with a 100,000-MWCO membrane, followed by an LPS-removal step, achieving a final endotoxin load of 27 EU per administration (LD immunization). This load increased to 13,600 EU for HD immunization because of phage instability.

We cannot rule out that endotoxin acted as an adjuvant during immunization, whatever the antigen source (phage or bacteria) under consideration. However, if endotoxin load is taken as a proxy for residual bacterial antigens, even the “purest” preparation still conferred protection against *P. aeruginosa*.

Because TFF-based purification (cross-flow filtration) is widely used in academic and pharmaceutical settings to produce clinical-grade phage [31, 32], the potential impact of residual bacterial antigens must be borne in mind when repeated administration is performed, particularly if a second treatment course is anticipated. From a more provocative, therapy-oriented perspective, our findings also question the relevance of striving for ever-purer preparations as an ultimate goal, since residual bacterial antigens might confer a beneficial effect (protection against the pathogen). This view faces two strong counter-arguments: phage preparations must comply with legally defined safety limits (for endotoxin in particular), and some bacterial antigens could be toxins or virulence factors. The latter limitation could nevertheless be circumvented by using dedicated production strains devoid of such unwanted antigens.

**Second**, in a worst-case scenario, we estimated the total neutralizing capacity of anti-phage antibodies in one mouse at 2.6×10⁷ phage particles. Extrapolating to the human body, and assuming similar immunization and neutralization behaviors, we obtained a total neutralizing capacity of 2.5×10¹⁰ PFU. While acknowledging the limitations of such an extrapolation— namely that immune responses are not strictly comparable, and that there are differences in mucosal immunity between humans and mice—this figure could be problematic, given that the phage doses administered to patients are often close to, or even lower than, this value.

**Third**, the clinical impact of neutralizing AP-Abs on recovery and phage therapy efficacy remains ambiguous: some studies correlate treatment failure with such antibodies [6, 12, 13], whereas others report no effect [6, 14, 15]. In light of our results, the absence of a negative effect during prolonged phage therapy might reflect bacterial antigenic stimulation provided by the phage preparation, counterbalancing neutralization of therapeutic phages. This may be especially important during very prolonged administration (e.g., over several months), as in phage therapy for non-tuberculous mycobacterial infections in immunocompromised patients [6]. Residual bacterial antigens may even be more immunogenic than intact bacterial cells, particularly for pathogens with an intracellular lifestyle or immune-masking strategies: lysis exposes intracellular antigens while releasing pathogen-associated molecular patterns (PAMPs), thereby enhancing antigen uptake, dendritic cell maturation, T-cell help and, ultimately, the generation of functional opsonizing antibodies [33]. We therefore hypothesize that an immune response directed against the pathogen and elicited by the phage preparation could enhance pathogen eradication — an unexpected beneficial effect — yielding favorable clinical outcomes that outweigh the negative impact of neutralizing AP-Abs.

**Fourth**, emerging evidence supports an indirect immune response associated with phage therapy, alongside direct IAP. Although often described simply by linking “phage” and “immunomodulation” without a strong mechanistic rationale, this controversial phenomenon nonetheless appears to be present [34–38]. However, because the readouts used to support a direct immunomodulatory effect of phage particles can often also be explained by residual bacterial antigens — and because the two are very difficult to disentangle experimentally — caution is warranted.

We therefore favor a more inclusive term: phage preparation-associated collateral immunomodulation (Prep-CIM). Prep-CIM may encompass three distinct mechanisms and triggering components that are frequently conflated in the literature: (1) a direct immunomodulatory effect of the phage particle itself (possibly mediated by an antiviral response, as observed with eukaryotic viruses [39–42]); (2) the release of bacterial antigens during phage therapy-induced lysis [43, 44]; (3) the presence of residual bacterial antigens in the phage preparation (the present work, and potentially two other studies, although the authors do not claim such a mechanism [45, 46]).

Although our interpretation differs, our observations are concordant with the work of Yikun Xing et al. [43]. Using a mouse model of peritonitis-associated bacteremia, those authors also observed protection against an *E. coli* ST131 isolate after repeated phage administration. Whereas they concluded that protective immunization was elicited by phage-induced bacterial lysis, our work shows that, in our model, protection against the pathogen was not linked to bacterial antigen release during the first phage challenge: no bacterial lysis could occur during the first infection, caused by a strain insensitive to our *Pseudomonas* phage and not even belonging to the *Pseudomonas* genus. We therefore clearly show that the “vaccination” observed here resulted solely from the phage preparation, without any requirement for bacterial lysis.

Our work has some limitations. Although robustly documented, our observations should not be directly extrapolated to other mammals, and especially not to humans; clinical trials should now take this immune component into account and analyze it whenever possible. Furthermore, although very unlikely, we cannot formally rule out that our observations could be explained by shared antigens between phage PAK_P4_CHA and strain CHA*_lumi_*. Finally, even though no obvious and plausible alternative explanation exists, we did not formally demonstrate that residual bacterial antigens were present in the phage preparation, or that they were directly responsible for the acquired antibacterial immunity observed.

Overall, our findings point to a likely underestimated role of residual bacterial antigens in phage preparations in shaping the host response to the pathogen and suggest that Prep-CIM warrants further investigation.

## MATERIAL AND METHODS

### Bacterial strains and culture conditions

We used the bioluminescent *Escherichia coli* strain 536*_lux_* [23] and *Pseudomonas aeruginosa* strain CHA*_lumi_* (a derivative of strain CHA [47]), both constitutively expressing the *luxCDABE* operon from *Photorhabdus luminescens*. Both strains were grown in Lennox Broth (LB) at 37 °C, 180 rpm.

### Phage and phage preparation

Phage PAK_P4_CHA was isolated after adaptation of PAK_P4 on strain CHAlumi (4 passages). After three plaque purification steps, it was sequenced (QB031831).

A purified PAK_P4_CHA suspension was obtained after propagation on CHA*_lumi_*. Briefly, a 500 mL bacterial culture (OD600 = 0.2) was infected at an MOI of 10⁻² and incubated at 37 °C with agitation. After lysis (OD600 < 0.1), the lysate was sterilized by filtration through two in-line filters (0.45 and 0.2 µm; Sartopore 300, Sartorius) after centrifugation to pellet the main debris (6,000 G, 30 min, 4 °C). The culture medium was removed and the product concentrated using a tangential flow filtration cassette (Vivaflow 200, 100 kDa, Sartorius) and sterile PBS (2.5 L). Endotoxins were removed by 2 passages through Pierce™ High-Capacity Endotoxin Removal columns (ThermoScientific); the final suspension was filter-sterilized (0.2 µm) and stored at 4 °C. Residual endotoxin was quantified (Endozyme II, BioMérieux): mice immunized with the low dose (LD, 5×10⁶ PFU) received 27 EU per dose, whereas high-dose mice (HD, 5×10⁷ PFU) received 13,600 EU. For treatment (one dose), all mice received the same phage dose (5×10⁶ PFU) but with different endotoxin content (27 EU for the LD group, 1,360 EU for the HD group), because the phage suspension lost titer between the two experiments and the stock was not as diluted for the second experiment.

### Animal model of acute pulmonary infection, bioluminescence recording

Eight-week-old BALB/c male mice (Janvier Laboratory) were housed in the animal facility of Institut Pasteur, in accordance with French and European regulations on the care and protection of laboratory animals. The project was authorized by national and local regulatory bodies (authorization APAFIS #57144-2025092515223719v2 and DAP250074). A total of 120 mice were used, distributed across 4 independent experiments, with 10 animals per group, corresponding to 2 independent replicates.

Mice were anesthetized by intraperitoneal injection of ketamine and xylazine in 0.9% NaCl (0.08 mg/g and 0.008 mg/g body weight, respectively). Exponentially growing cultures of 536*_lux_* or CHA*_lumi_* were washed three times in PBS and adjusted to 1.25×10⁸ CFU/mL (536*_lux_*) or 5×10⁷ CFU/mL (CHA*_lumi_*) in PBS, using a known relationship between OD_600_ and titer. Anesthetized mice were infected with a single intranasal administration of 40 µL (5×10⁶ CFU for 536*_lux_*; 2×10⁶ CFU for CHA*_lumi_*). At 2 h post-infection, mice received 40 µL of phage suspension intranasally to mimic phage delivery to the lung (low dose: 5×10⁶ PFU, or high dose: 5×10⁷ PFU; separate groups). Immunization was repeated every 24 h, for a total of 4 administrations.

Infection progression was monitored in live animals by measuring bacterial luminescence (IVIS Spectrum, Perkin Elmer) in the lung area, under isoflurane anesthesia. Living Image software (v4.8.4, Revvity, UK) was used to quantify emitted photons within a constant region of interest (2.5×3.0 cm) applied to the chest area.

During the first infection, either 536*_lux_* suspension or PBS was inoculated. Mice were weighed regularly during the week of infection, then twice weekly for two weeks. Twenty-one days after the first infection, mice were infected with CHA*_lumi_* and treated 2 h later with either phage PAK_P4_CHA or PBS.

Twenty hours after the second infection, lungs were collected and kept on ice in C tubes (gentleMACs™, Miltenyi Biotec) containing 1 mL PBS before homogenization (Oligo-Macs, Miltenyi Biotec). After brief centrifugation (30 s, 3,000 g), the supernatant was collected, serially diluted, and plated on cetrimide agar for CFU counting or on LB Lennox agar overlaid with *P. aeruginosa* for PFU counting. Remaining volumes were stored at −20 °C.

Blood was collected into tubes, left at room temperature for 30 min to clot, then centrifuged at 1,000 g for 45 min at 4 °C; serum was collected and stored at −20 °C.

### Phage quantification by qPCR

From lung homogenates, 100 µL were taken for qPCR. Tris buffer (50 mM, pH 7.5, 100 µL) was added before clarification (10 min, 5,000 g, 4 °C). DNAse I (0.02 U/µL final) and RNAse A/T1 mix (0.35 mg/µL final; both Thermo Fisher Scientific) were added to the supernatant to remove free bacterial or viral nucleic acids. After incubation (30 min, 37 °C, shaking), DNAse was inactivated with EDTA (15 mM final, 10 min at 75 °C). Samples were centrifuged (10 min, 5,000 g) and supernatants stored.

Two µL of each sample served as template with 450 nM of each primer (F-ACGCCAGACCGAAGACAACT, R-CGTTCCAATCTCCCGCAACG) targeting the terminase large subunit gene. Reactions used PowerSYBR Green PCR master mix (Applied Biosystems) in 15 µL on a Bio-Rad CFX Opus 96 Real-Time PCR System: capsid denaturation at 95 °C for 20 min, then 40 cycles of 95 °C for 10 s and 60 °C for 60 s. Fluorescence (FAM; Ex/Em 465/510 nm) was measured at each cycle end, and melting curve analysis verified product specificity. DNA copy numbers were determined by comparing cycle threshold (Ct) values to a standard curve from a sample of known DNA concentration. Genomic DNA for standards was extracted using the Wizard Plus DNA purification system (Promega); DNA concentrations were measured at 260 nm (BioSpectrometer, Eppendorf) and converted to gene copies/mL using genome length and concentration with the Technology Network Copy Number Calculator (https://www.technologynetworks.com/tn/tools/copynumbercalculator).

### Homemade ELISA to detect IgG against PAK_P4_CHA

High-binding polystyrene 96-well plates (Greiner Bio-One, Ref. 655081, Austria) were coated overnight at 4 °C with 100 µL PAK_P4_CHA diluted in alkaline buffer (Na₂CO₃ 30 mM, NaHCO₃ 70 mM, pH 9.6) at 1×10⁹ PFU/mL. Plates were washed 4 times (PBS + 0.05% Tween 20), blocked with 150 µL of 3% BSA in PBS (2 h, room temperature, RT), and washed again. Serial dilutions of mouse sera (1:4 to 1:65,536; 100 µL) were added in duplicate and incubated 2 h at RT. After washing, 100 µL of HRP-conjugated secondary antibody diluted 10⁵-fold in PBS-BSA 3% was added for 2 h. Two secondary antibodies were used: anti-mouse IgG (Ab6789, Abcam, Cambridge, UK) and anti-guinea pig IgG (Ab6908, Abcam) as positive control. After a final wash, the reaction was developed with 100 µL TMB Substrate Reagent Set BD OptEIA (BD Biosciences, France) for 30 min, stopped with 100 µL of 2 M H₂SO₄, and read at 450 nm (Tecan Spark, Switzerland). Negative controls were sera from healthy, unmanipulated animals used only for blood collection; the positive control was commercially purified polyclonal IgG from guinea pigs immunized against PAK_P4 (Covalab, France). ELISA reproducibility and robustness were validated across experimenters, spectrophotometers and TMB substrate batches by assaying the positive control. Blank-subtracted mean optical densities of duplicates were plotted against serum dilution (log scale), and a nonlinear regression using a four-parameter logistic equation determined the EC₅₀.

### Homemade ELISA to detect IgG against outer membrane proteins of CHA*_lumi_*

This ELISA followed the same steps, except that plates were coated with 100 µL of outer membrane protein (OMP) extract in alkaline buffer (5 µg/L final). OMP extraction used an N-lauryl sarcosine and ultracentrifugation-based protocol applied to CHA*_lumi_*, adapted from [48]. The negative control was as described above. Three positive controls were used: (1) commercially purified polyclonal IgG from rabbits immunized against *P. aeruginosa* strain PAK (Covalab, France; customized production), previously shown to detect CHA*_lumi_* OMP; (2) anti-*P. aeruginosa* porin F antibody (Ab316973, Abcam, rabbit); (3) anti-*P. aeruginosa* membrane protein B11 antibody (Ab35835, Abcam, mouse). Matching secondary HRP-coupled antibodies were used (Ab6789 anti-mouse IgG, 10⁵-fold; Ab97064 anti-rabbit IgG, Abcam, 10⁴-fold).

### Neutralization assays against PAK_P4_CHA

Due to limited serum volume per animal, neutralization assays were performed on pooled serum from the 5 mice of each sub-group (low and high immunization dose), i.e. 2 pooled samples per group.

All dilutions were performed with 3% BSA in PBS. Pooled sera were heat-inactivated (56 °C, 30 min) to eliminate complement activity. Sera, along with positive controls (Covalab guinea pig polyclonal antibodies against PAK_P4), were serially diluted 4-fold from 1:1 (undiluted) to 1:4,096, extended to 1:16,384 for the positive control; a buffer-only sample served as negative control. Each serum dilution (30 µL) was mixed with an equal volume of PAK_P4_CHA suspension (1×10⁶ PFU/mL) and incubated statically for 30 min at 37 °C. Each mix was titrated by spot test on strain PAK, selected to avoid counting inaccuracies caused by the mucoid phenotype of CHA (EOP of the assessed phage was 1 on both strains). Titers were plotted against serum dilution (log scale) and a nonlinear regression using a four-parameter logistic equation determined the NT₅₀, defined as the reciprocal of the serum dilution giving a 50% reduction in viral infectivity relative to virus-only controls.

### Immunofluorescence

Due to limited serum volume, immunofluorescence was performed on pooled serum from the 5 mice of each sub-group immunized with the low dose only (1 pooled sample per group).

One mL of an overnight CHA*_lumi_* culture was washed twice in PBS and resuspended in 1 mL PBS. Ten µL of a 10-fold dilution was spotted onto poly-L-lysine-coated glass slides. After drying, bacteria were fixed with 4% paraformaldehyde (15 min) and washed 3 times. PBS-BSA 1% was added for 2 h to block nonspecific binding. Then 50 µL of diluted serum (dilution factor 2) was added for 2 h at RT. After 3 washes, an Alexa Fluor-coupled secondary antibody (goat anti-mouse IgG AF555, 1/1500, Ref. A32727, Thermo Fisher) was added for 1 h. The positive control was commercial purified polyclonal IgG from rabbits immunized against *P. aeruginosa* strain PAK (Covalab, France; customized production), known to also target CHA*_lumi_* outer membrane proteins, detected with goat anti-rabbit IgG AF488 (1/1500, Ref. A32731, Thermo Fisher). After 3 washes, bacterial DNA was stained with DAPI (D1306, Thermo Fisher, 1/4000). Slides were mounted with Fluoromount-G (Thermo Fisher) and imaged on an Olympus IX81 inverted fluorescence microscope (100× objective).

### Statistical analysis, missing data and data completeness

All analyses used GraphPad Prism v11 (GraphPad Software, La Jolla, CA). Normality was checked with the Shapiro-Wilk test. Results are expressed as mean ± SD when normally distributed, otherwise as median (25th, 75th percentile). Comparisons of one parameter between two groups used Welch’s test or the Mann-Whitney test accordingly. For the effect of multiple factors on a given parameter, we used a mixed-effects model because some data were missing, preventing use of two-way ANOVA. A p-value < 0.05 was considered significant.

Values were occasionally missing, for example due to insufficient blood volumes or premature death of an animal; missing data did not exceed 9% for any parameter. A table showing data completeness for all parameters is provided in the **Supplementary Material**.

## Acknowledgments

We thank the members of the animal facility of Institut Pasteur. We also thank AP-HP (Assistance Publique-Hôpitaux de Paris) for supporting LT through the “Année Médaille” funding program (Master research project), Agence Régionale de Santé Occitanie for supporting BG through the “Année Recherche” funding program (Master research project), and the endowment fund Villa M for their support (10 K€). This work was partially supported by a grant from the National Institutes of Health (1R01AI146592 to LD).

