## Supplemental Material for "Repeated phage administration in a mouse model of pneumonia triggers antibody responses against both the phage and its host bacterium"

associated with the manuscript entitled

#### Content



**A. Supplementary Tables and Figures:**

- **Table S1**. Description of animal groups — Page 2
- **Table S2.** Features of interest of the involved phages — Page 3
- **Figure S1**. ELISA, IgG anti-PAK_P4_CHA, absorbance values (all animals) — Page 4
- **Figure S2**. ELISA, IgG anti-PAK_P4_CHA, $EC_{50}$ (immunized animals) — Page 5
- **Figure S3**. Neutralization assay (PAK_P4_CHA) — Page 6
- **Figure S4.** Taxonomy tree of the involved phages — Page 7
- **Figure S5.** Multiple sequence alignment of MCP amino acid sequence — Page 8
- **Figure S6.** Neutralization assay on three other *Pseudomonas* phages — Page 9
- **Figure S7**. ELISA, IgG anti-CHA outer membrane proteins (all animals) — Page 10
- **Figure S8**. Evolution of body weight after the first infection — Page 11
- **Figure S9**. Body weight variation according to immunization dose — Page 12

**B. Supplementary Methods**

- **Missing data and data completeness (Table S3)** — Page 13
- **Calculation for total serum neutralizing capacity** — Page 13

### A. Supplementary Tables and Figures

| Name of groups | Color / symbol | (n) | $1^{st}$ infection | Immunization | $2^{nd}$ infection | Treatment |
|---|---|---|---|---|---|---|
| **A** | □ | 5 | $536_{lux}$ | PAK_P4_CHA LD | $CHA_{lumi}$ | **Mock (PBS)** |
| | ■ | 5 | $536_{lux}$ | **PAK_P4_CHA HD** | $CHA_{lumi}$ | **Mock (PBS)** |
| **B** | □ | 5 | $536_{lux}$ | PAK_P4_CHA LD | $CHA_{lumi}$ | PAK_P4_CHA |
| | ■ | 5 | $536_{lux}$ | **PAK_P4_CHA HD** | $CHA_{lumi}$ | PAK_P4_CHA |
| **C** | ⊠ | 10 | $536_{lux}$ | **Mock (PBS)** | $CHA_{lumi}$ | PAK_P4_CHA |
| **D** | ⊠ | 10 | $536_{lux}$ | **Mock (PBS)** | $CHA_{lumi}$ | **Mock (PBS)** |
| **E** | □ | 5 | $536_{lux}$ | PAK_P4_CHA LD | no infection and no treatment<br>Sacrificed at D20 | |
| | ■ | 5 | $536_{lux}$ | **PAK_P4_CHA HD** | no infection and no treatment<br>Sacrificed at D20 | |
| **A’** | △ | 5 | **Mock (PBS)** | PAK_P4_CHA LD | $CHA_{lumi}$ | **Mock (PBS)** |
| | ▲ | 5 | **Mock (PBS)** | **PAK_P4_CHA HD** | $CHA_{lumi}$ | **Mock (PBS)** |
| **B’** | △ | 5 | **Mock (PBS)** | PAK_P4_CHA LD | $CHA_{lumi}$ | PAK_P4_CHA |
| | ▲ | 5 | **Mock (PBS)** | **PAK_P4_CHA HD** | $CHA_{lumi}$ | PAK_P4_CHA |
| **C’** | ◭ | 10 | **Mock (PBS)** | **Mock (PBS)** | $CHA_{lumi}$ | PAK_P4_CHA |
| **D’** | ◭ | 10 | **Mock (PBS)** | **Mock (PBS)** | $CHA_{lumi}$ | **Mock (PBS)** |
| **E’** | △ | 5 | **Mock (PBS)** | PAK_P4_CHA LD | no infection and no treatment<br>Sacrificed at D20 | |
| | ▲ | 5 | **Mock (PBS)** | **PAK_P4_CHA HD** | no infection and no treatment<br>Sacrificed at D20 | |
| **Control** | ★ | 5 | Healthy and unmanipulated mice | | | |

**Table S1. Definition of the different groups of animals with the corresponding color code and symbols, consistent across all figures in the manuscript and supplemental material.** The number of animals used in each group is indicated in the third column. PBS: Phosphate-buffered saline. LD: low immunization dose of phage ($5x10^6$ PFU), HD: high dose ($5x10^7$ PFU).

| Phage | Genome size / RefSeq | Morphology | MCP length (aa) /ProteinID | Family | Genus |
|---|---|---|---|---|---|
| **PAK_P4_CHA** | 93 147 bp / QB031831 | Myovirus | 344 / YGX45444 | *Vandenendeviridae* | *Pakpunavirus* |
| **PAK_P2** | 92 495 bp/ NC_022967.1 | Myovirus | 344 / YP_008857046.1 | *Vandenendeviridae* | *Pakpunavirus* |
| **CHA_P1** | 88 255 bp / NC_022974 | Myovirus | 351 / YP_008858029.1 | *Vandenendeviridae* | *Nankokuvirus* |
| **LUZ19v** | 43 548 bp/ NC_010326.1 | Podovirus | 335 / YP_001671977.1 | *Autoscriptoviridae* | *Phikmvvirus* |

**Table S2. Phages involved in the analysis and features of interest**

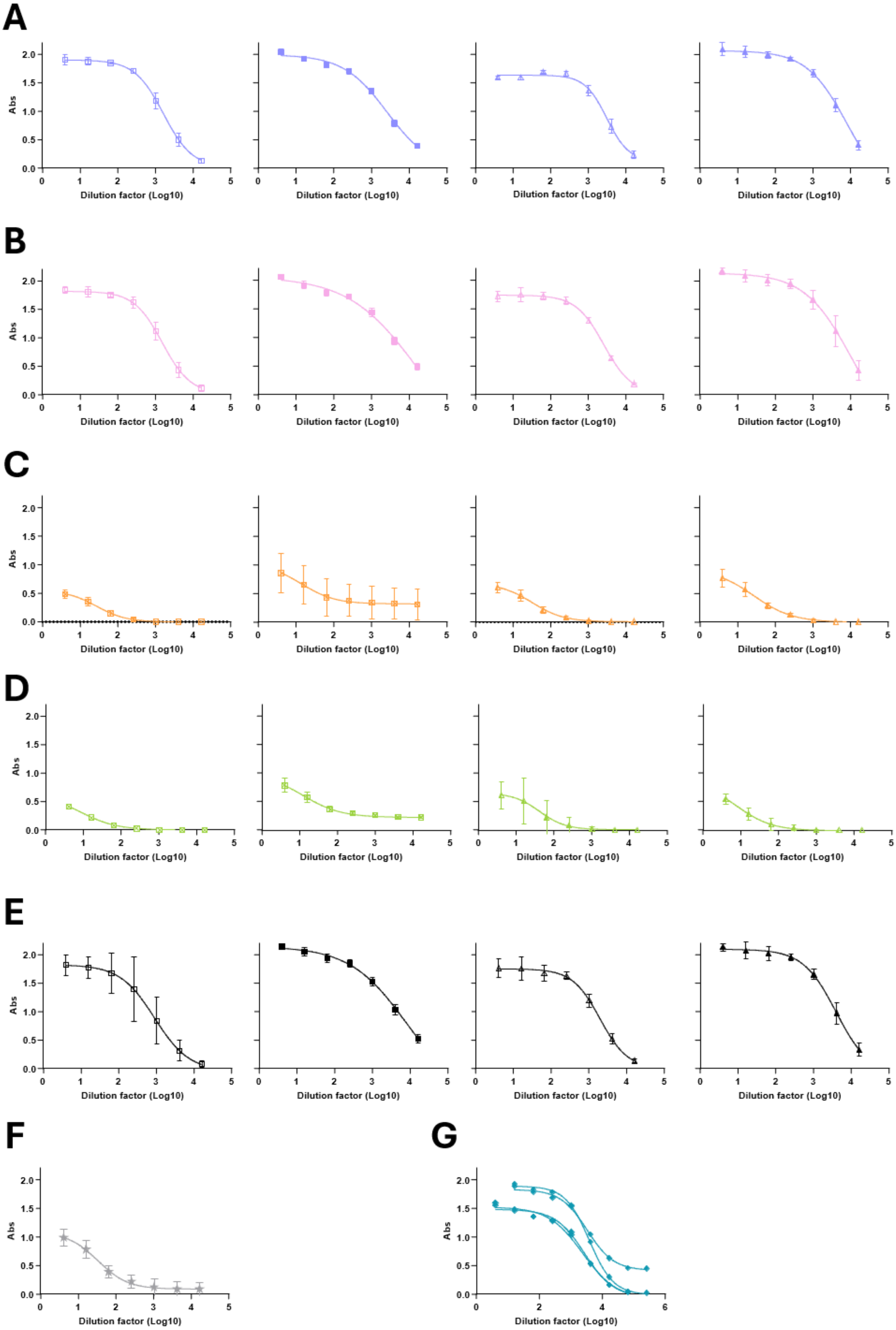


**Figure S1**. **ELISA absorbance values for detection of serum IgG directed against phage PAK_P4_CHA.** Each curve represents the result (mean ±SD) of merged individual assays (one assay per mice, 5 mice per sub-group). **Panels A to E** refer to group A to E (see **Table S1** for full legend). **Panel F** is the negative control (signal obtained with healthy unmanipulated mice, n=5). **Panel G** is the positive control (signal obtained from 4 independent experiments with commercially purified IgG obtained from guinea pigs immunized against phage PAK, custom production, see **Methods**).

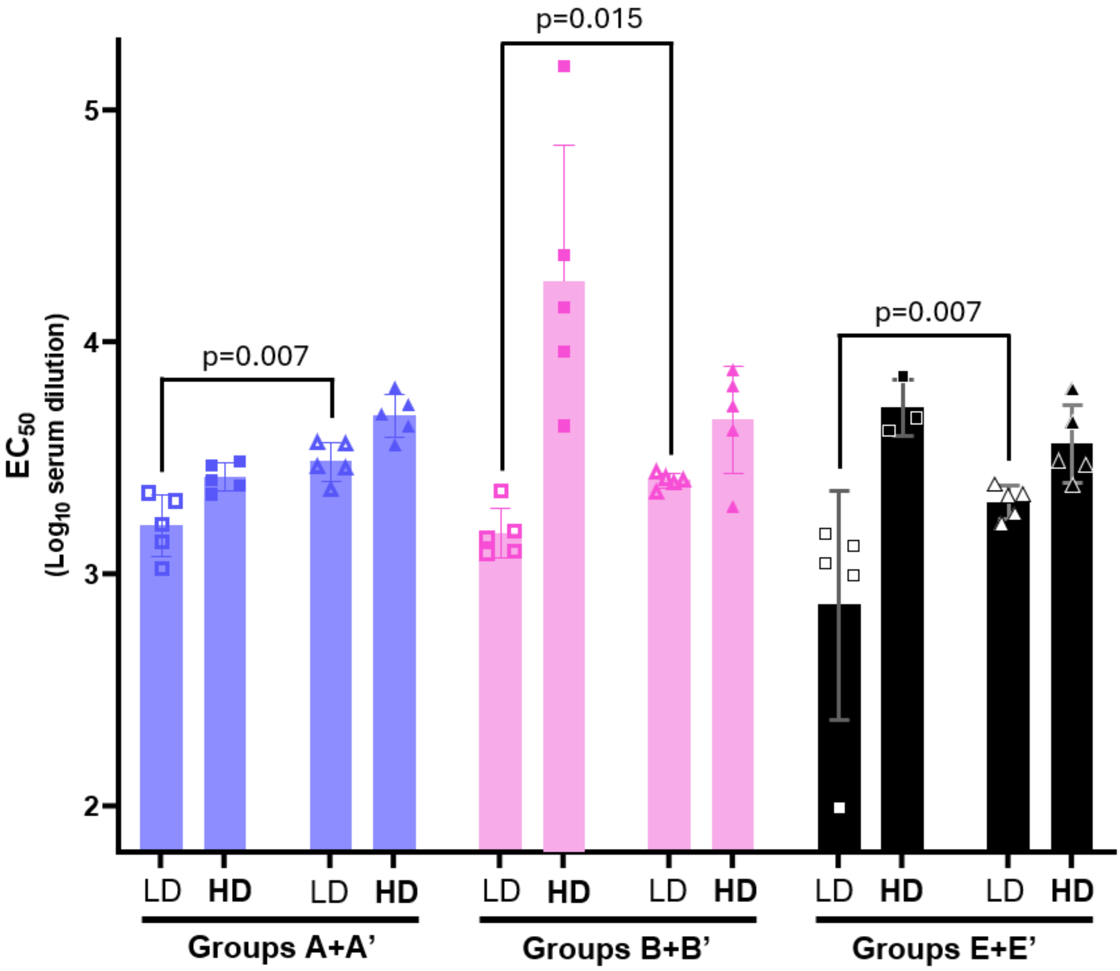


**Figure S2. Mean (with SD) and individual IgG $EC_{50}$ values obtained by ELISA targeting phage PAK_P4_CHA in subgroups of animals immunized with a low dose (LD, $5.10^6$ PFU, empty symbols) or a high dose (HD, $5.10^7$ PFU, color-filled symbols) of phage.** Purple bars correspond to group A and A’; pink to group B and B’, black to group E and E’. Squares correspond to animals which underwent an acute lung infection at the beginning of the immunization course (*E. coli* $536_{lux}$, group A, B, E) whereas triangles correspond to mock-infected animals (PBS, group A’, B’, E’). See **Table S1** for full legend. Indicated p value: Mann-Whitney test.

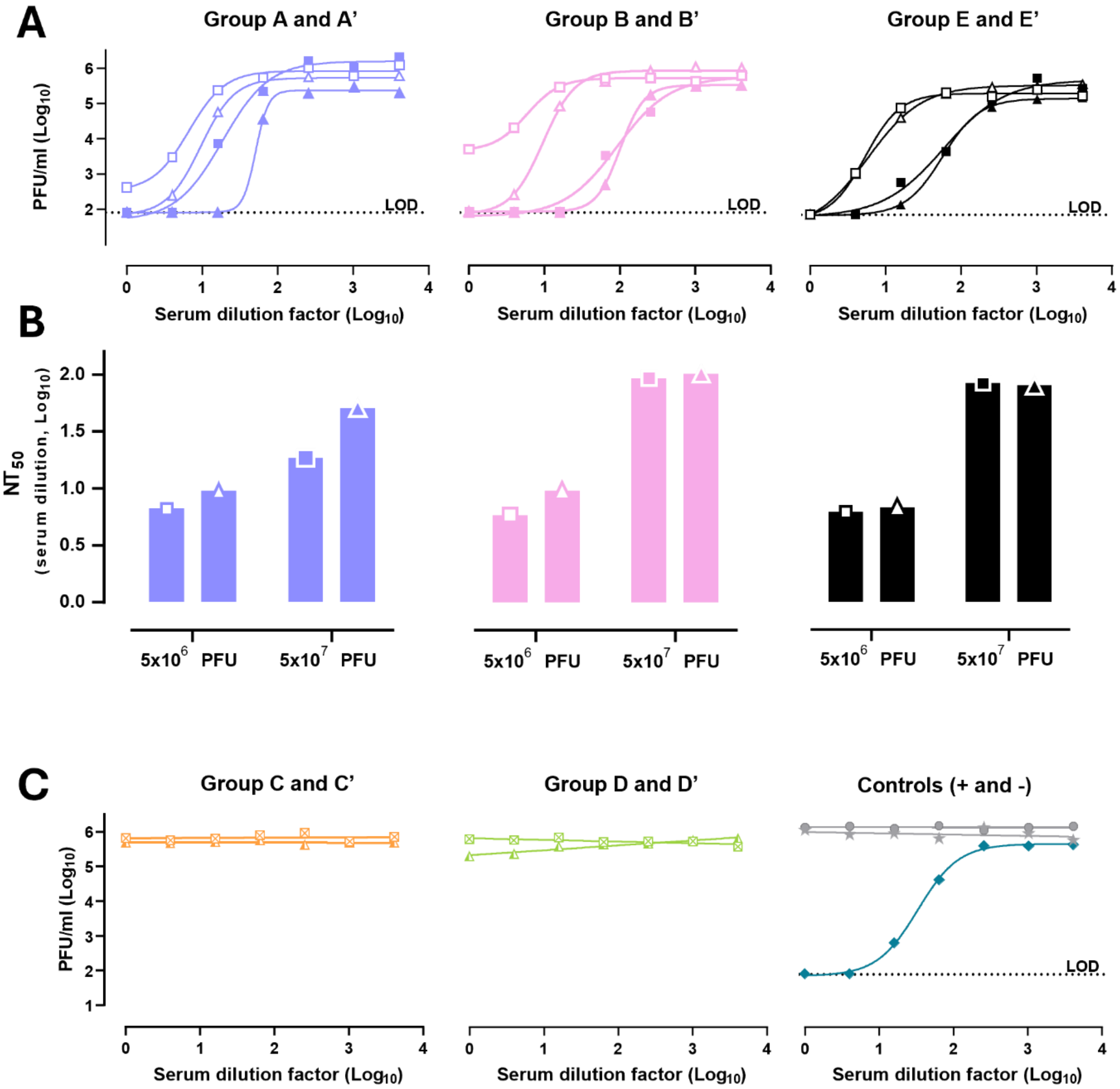


**Figure S3. Neutralization assays from mice sera (panel A and C), with derived neutralization titer ($NT_{50}$, Panel B), according to groups and amount of phage used for immunization**. A PAK_P4_CHA phage suspension of known titer ($10^6$ PFU/mL) was mixed with an equal volume of various mice serum dilution and incubated at 37 °C before being titrated by plaque assay (see **Methods**). Each neutralization curve was obtained with pooled serum from animals (n=5) belonging to the same group and sub-group (defined by its immunization dose). Groups A+A’ (purple), B+B’ (pink) and E+E’ correspond to immunized animals with PAK_P4_CHA. Groups C+C’ (orange) and D+D’ (green) correspond to animals which received PBS as mock immunization. See **Table S1** for full legend. Negative control (grey line, circles and stars) corresponds to serum of healthy unmanipulated mice (pooled serum, 2x5 mice) and positive control (turquoise line, diamonds) corresponds to the signal obtained from commercially purified polyclonal IgG obtained from guinea pigs immunized against phage PAK_P4.

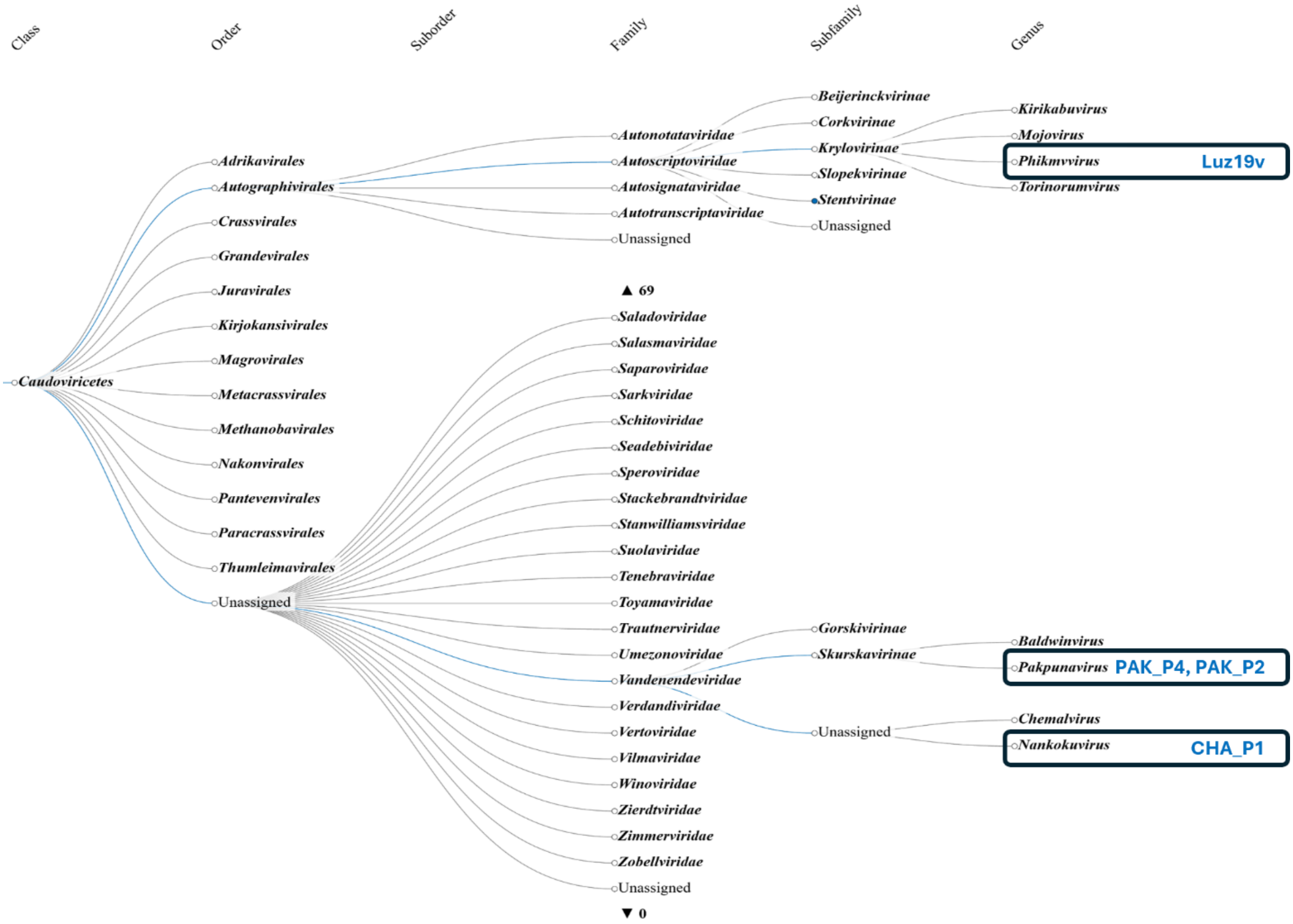


**Figure S4. Taxonomy tree obtained with the web-based Visual Taxonomy Browser (*International Committee on Taxonomy of Viruses,* August 2026, Visual Taxonomy Browser | ICTV).**

CLUSTAL Omega (1.2.4) multiple sequence alignment of MCP

```
Luz19          ----MSFL-------NDLTR-----PNYAGKNADVDI--------------HLEEHLGI-  29
PAK_P4_CHA      MANTRSYLNDGQFYIADQTENLLIIPNTWTLVENMGVFTSEGVTQNTVQFEEIETRYGLV 60
PAK_P2          MANTRSYLNDGQFYIADQTENLLIIPNTWTLVENMGVFTSEGVTQNTVQFEEIETRYGLV 60
CHA_P1          MRPIPS--LQNNFEYTDLTEPMILIPNVWGLTQQLGIFGVDRTTQESVTLEEITKSFGLM 58
                     *          * *.     **      ::.:              .:    *:

Luz19           ----------------------VDKHFAYTSKFAPLMNIRDLRGSNVVRLDRLGNVEAKG 67
PAK_P4_CHA      KDAIRGTRHQVASDQRRQLRAFAIPHFNQDDYI----TPEDIQGKRAFGADREETLNEVR 116
PAK_P2          KDAIRGTRHQVASDQRRQLRAFAIPHFNQDDYI----TPEDIQGKRAFGADREETLNEVR 116
CHA_P1          EDIHRGARHQVGRDYDRQMRTFAVPHFTYDDYI----TPRDIQGKRAYGKQELETLDQVR 114
                                      .  **   . :    . .*::*...   :.  .::

Luz19           RRAGEELERSRVVNDKWNLTVDTL---------LYLRH---QFDHQDEWTQSFDMRKEVA 115
PAK_P4_CHA      ARKLET------IRRNWANTAEVASVSAIVTGKSYAPA----GTIEYDWYDLMGKTRKVV 166
PAK_P2          ARKLET------IRRNWANTAEVASVSAIVTGKSYAPA----GTIEYDWYDLMGKTRKVV 166
CHA_P1          MRKLER------LRGTHAATMEFARMHTLVTGKPYTPNNTVGGATGYDWYQEFGKTRFEV 168
                 *  *       :. .   * :            *            :* : :.  :  .

Luz19           ELDGQELARKFDQACLIQVIKAAAMDAPVDLEDAFSPGVLEKLDLTGLTAKQAADKIVRM 175
PAK_P4_CHA      G-----------------------------------------FDLTN-----PTADVMGK 180
PAK_P2          G-----------------------------------------FDLTN-----PTADVMGK 180
CHA_P1          N-----------------------------------------FELDT-----PTTNILEK 182
                                                          ::*        : .::

Luz19           HRRVVETFIDRDLGDAVYSEGLTPMSPRVFSLLLEHDKLMNVEYQATGATNDYVKSRVAI 235
PAK_P4_CHA      TEEIFVHMQDNSQDGLIRGDFVALCSPEFFTALINHPSIKEF-YKAYQASPQYWRERLTA 239
PAK_P2          TEEIFVHMQDNSQDGLIRGDFVALCSPEFFTALINHPSIKEF-YKAYQASPQYWRERLTA 239
CHA_P1          SELVYAHMQDEAYTGGVVGDVIAICSPEFFSKLISHPTVVEA-YKYYASQPQILRERLRA 241
                 . :   : *.   . : .: ::  **..*: *:.* .: :  *:   :  :  :.*:

Luz19           L-----------NGVKVLETPR-----FATKAIAAHPLGRHFNVSAEESERQIAL-FLPS 278
PAK_P4_CHA      RGLDLRFREFYFGNIHFIEYRGVDP-----YGNRLIPAGDAYFIPTD-SGDLFARYFGPG 293
PAK_P2          RGLDLRFREFYFGNIHFIEYRGVDP-----YGNRLIPAGDAYFIPTD-SGDLFARYFGPG 293
CHA_P1          RGFDARYREFYFGNVLYIEYRGGFQGRPGGEKRRYVPAGEAVFIPGSGTEDLFKTFFAPA 301
                            ..:  :*                 * *    :  . :   :   * *.

Luz19           KTLIT-----------AQVAPVQA-KLWEDNEKFSWVLDTFQMYNIGARRPDTAGAIELK 326
PAK_P4_CHA      STFDDLGTLGKELYATERMAEDRRSILIETESNFIHVLRRPQMIVRGTVNA--------- 344
PAK_P2          STFDDLGTLGKELYATERMAEDRRSILIETESNFIHVLRRPQMIVRGTVNA--------- 344
CHA_P1          SKFEHVNTPGEESYAFEYVDPKGEFLEINSETNFINVLMYPQLVVKGKAA---------- 351
                ..:               :         : : :*  **   *:   *

Luz19           GIGAFDITA 335
PAK_P4_CHA      --------- 344
PAK_P2          --------- 344
CHA_P1          --------- 351
```

**Figure S5. Multiple sequence alignment of MCP amino acid sequence for the four considered phages.**

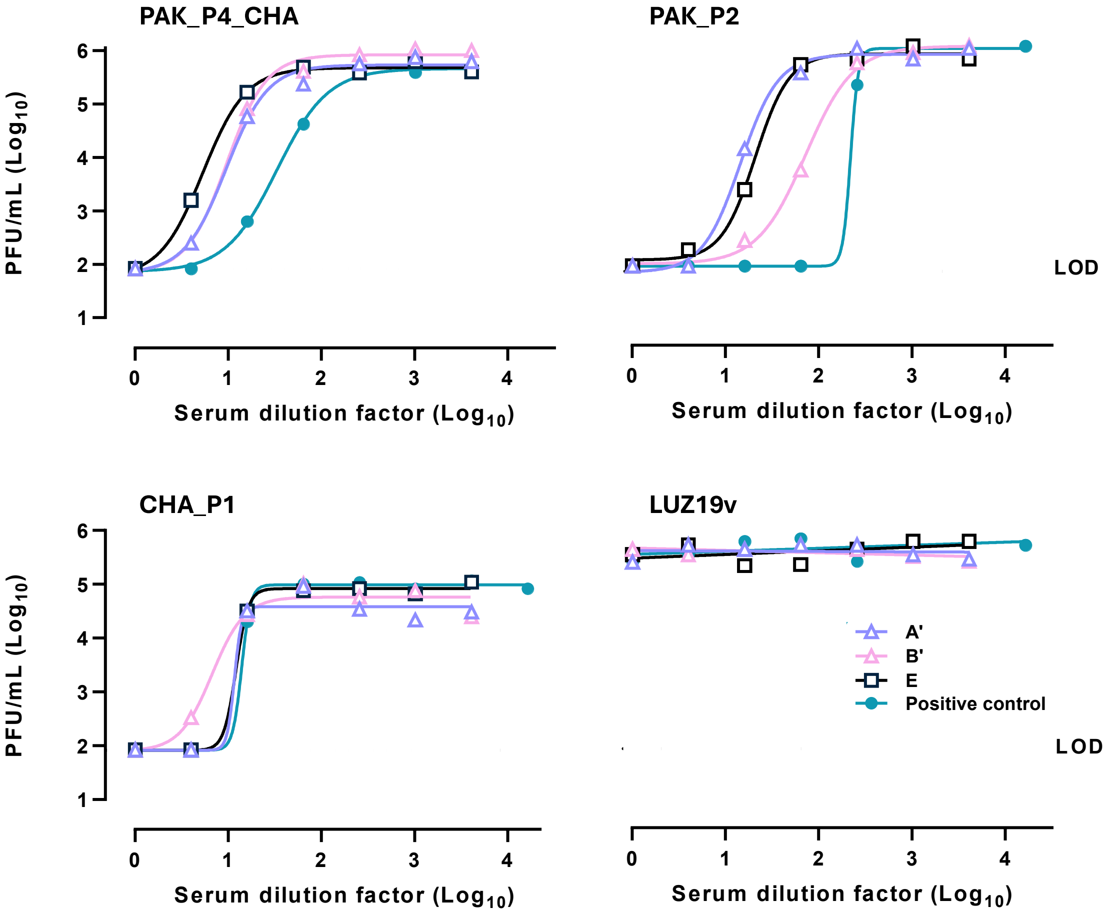


**Figure S6. Neutralization assay on PAK_P4_CHA and three other Pseudomonas phages (PAK_P2, CHA_P1 and LUZ19v)**. Sera from three groups of mice (pooled n=5, each), all immunized with the low dose of phage PAK_P4_CHA (group A’: purple; group B’: pink; group E: black), were used to neutralize phages PAK_P4_CHA, PAK_P2, CHA_P1 and LUZ19v. The curve in turquoise represents the neutralization obtained with purified polyclonal IgG from guinea pigs immunized against phage PAK_P4 (positive control).

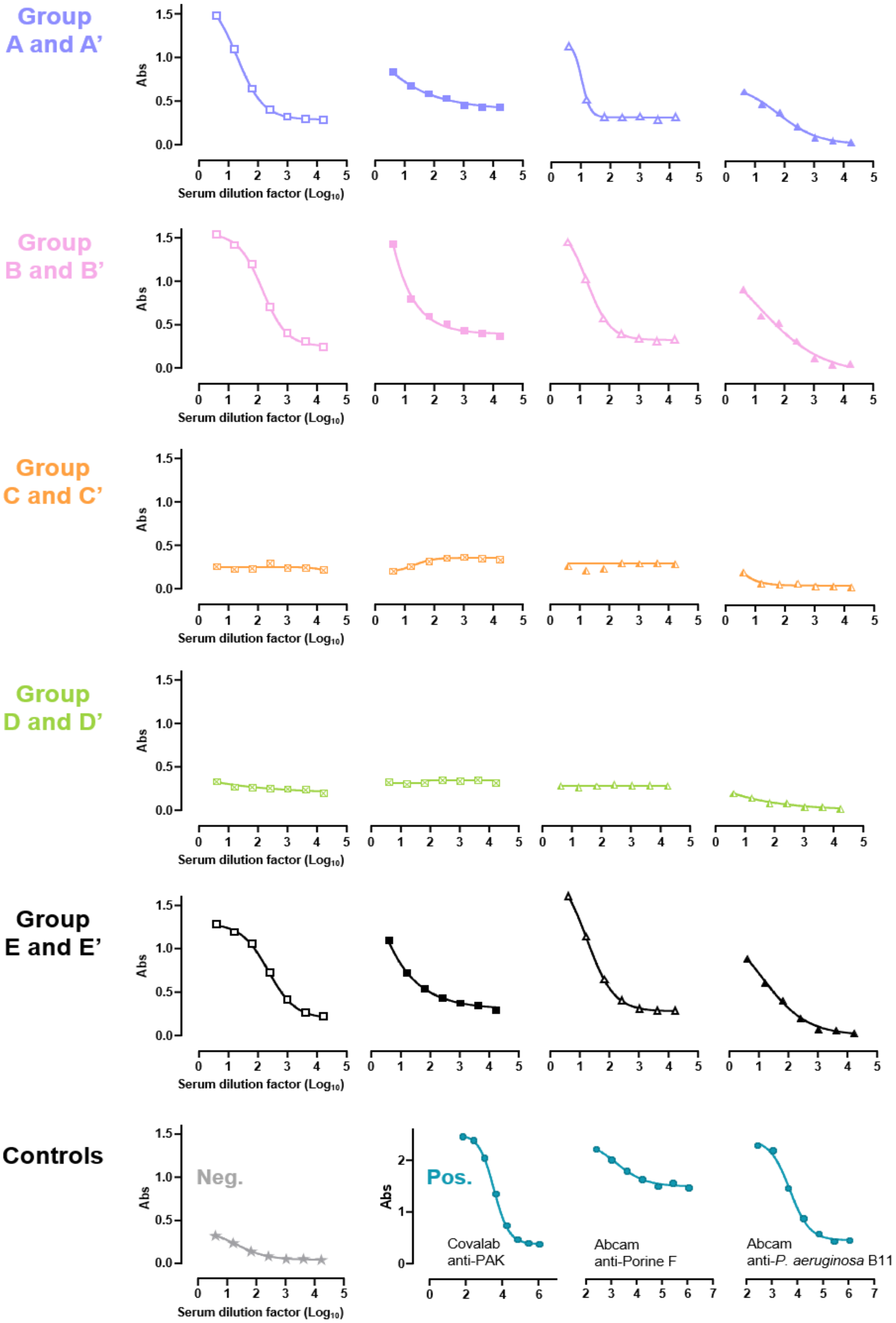


**Figure S7. ELISA for detection of serum IgG directed against outer membrane proteins of *P. aeruginosa* $CHA_{lumi}$.** Each curve represents the result of the assay, obtained from pooled serum of animal (n=5) belonging to the same group and subgroup. Negative control (grey line with stars) corresponds to serum of healthy untouched mice (pooled serum, 5 mice). Positive controls (turquoise lines with dots) correspond to the signal obtained with commercially purified IgG obtained from rabbit immunized against *P. aeruginosa* strain PAK (custom production) or other ready-to-use commercial antibodies targeting *P. aeruginosa* outer membrane proteins (see **Methods**). See **Table S1** for full legend.

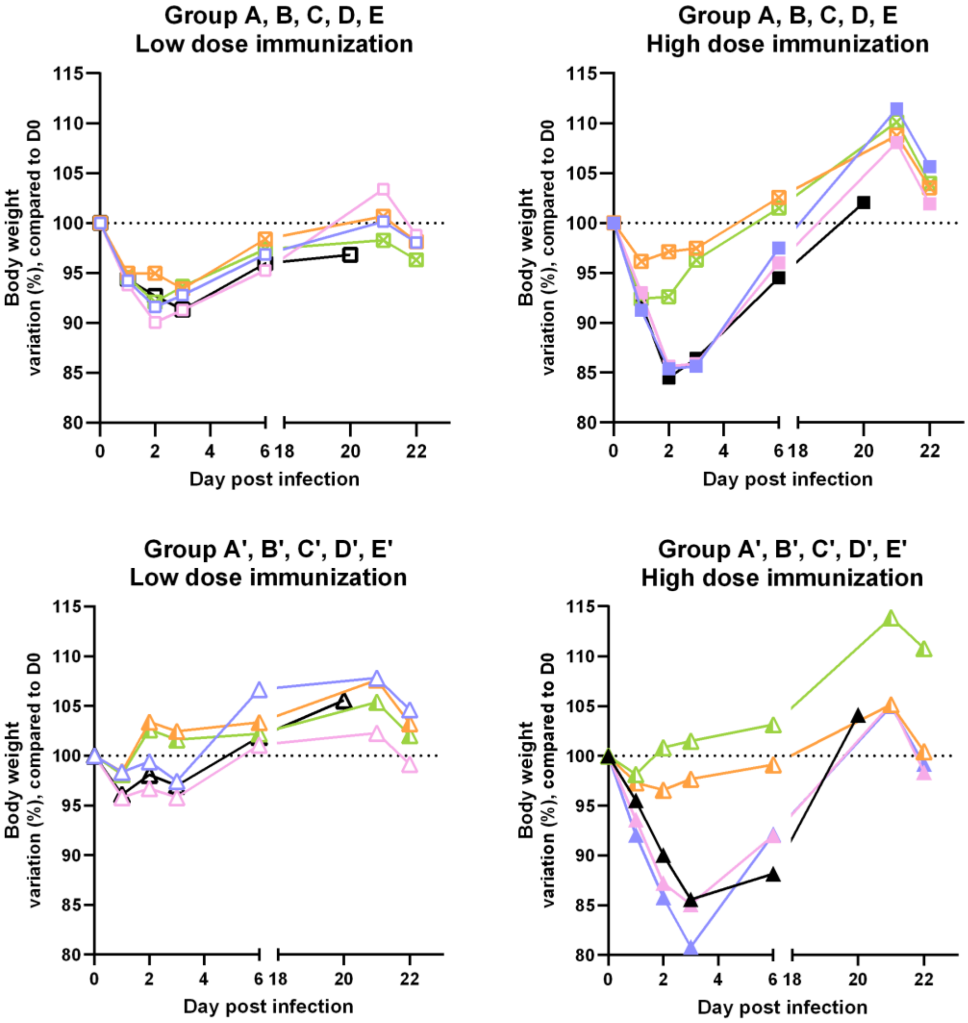


| Groups | $1^{st}$ infection | Immunization | Symbol | $2^{nd}$ infection | Treatment |
|---|---|---|---|---|---|
| A | $536_{lux}$ | PAK_P4_CHA | □ *or* ■ | $CHA_{lumi}$ | Mock (PBS) |
| B | $536_{lux}$ | PAK_P4_CHA | □ *or* ■ | $CHA_{lumi}$ | PAK_P4_CHA |
| C | $536_{lux}$ | Mock (PBS) | ⊠ | $CHA_{lumi}$ | PAK_P4_CHA |
| D | $536_{lux}$ | Mock (PBS) | ⊠ | $CHA_{lumi}$ | Mock (PBS) |
| E | $536_{lux}$ | PAK_P4_CHA | □ *or* ■ | no infection and no treatment | |
| A’ | Mock (PBS) | PAK_P4_CHA | △ *or* ▲ | $CHA_{lumi}$ | Mock (PBS) |
| B’ | Mock (PBS) | PAK_P4_CHA | △ *or* ▲ | $CHA_{lumi}$ | PAK_P4_CHA |
| C’ | Mock (PBS) | Mock (PBS) | ◭ | $CHA_{lumi}$ | PAK_P4_CHA |
| D’ | Mock (PBS) | Mock (PBS) | ◭ | $CHA_{lumi}$ | Mock (PBS) |
| E’ | Mock (PBS) | PAK_P4_CHA | △ *or* ▲ | no infection and no treatment | |

**Figure S8. Relative variation of body weight of mice over time (compared to the day of infection, defined as D0).** Each symbol represents the mean weight obtained from the 5 animals belonging to the same group and sub-group, as assigned by symbols and colors (see **Table S1** for full legend). Graphs are separated according to the immunization dose of phage used (low dose on left graphs, high dose on right graphs) and to the presence or absence of infection (*E. coli* $536_{lux}$ on group A, B, C, D, E, upper graphs or PBS on groups A’, B’, C’, D’, E’, lower graphs).

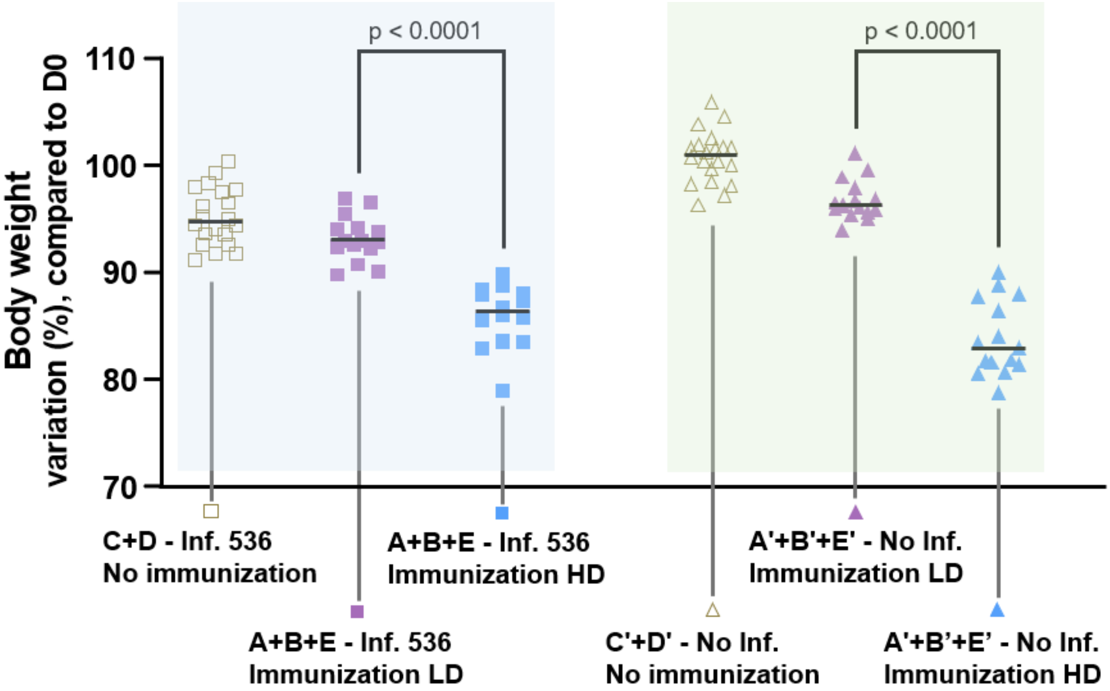


**Figure S9. Comparison of mice body weight relative variation at Day 3 p.i. (percentage variation compared to the day of infection, defined as D0) according to immunization dose (low dose: LD, high dose: HD).** Squares correspond to animals that underwent an acute lung infection at the beginning of the immunization course (*E. coli* $536_{lux}$, group A, B, C, D, E), whereas triangles correspond to mock-infected animals (PBS, group A’, B’, C’, D’, E’). Non-immunized animals are represented with empty symbols, whereas the immunized mice are represented with filled symbols. Indicated p-value: Welch’s test.

### B. Supplementary Methods

#### Missing data and data completeness

In some cases, missing values are present for a given parameter due to unplanned events, exploratory investigations to test other method/assay or non-robust non-linear regression for $NT_{50}$ / $EC_{50}$ calculations. Unplanned events comprised premature or unexpected death of an animal or insufficient volume of blood. Exploratory investigations correspond to the carrying out of bronchoalveolar lavage in 1 animal of each subgroup during the second replication of the experiment, to investigate lung infection and immune response at the cytological level.

Missing data did not introduce asymmetry and bias between groups. A table summarizing data completeness is provided below (**Table S3**).

| | Total number of involved animals | Numbers of animals (or analysis) involved per group | | | | | | | | | | | Final numbers of available parameters | Data completeness (%) |
|---|---|---|---|---|---|---|---|---|---|---|---|---|---|---|
| **Parameters** | | **A** | **A'** | **B** | **B'** | **C** | **C'** | **D** | **D'** | **E** | **E'** | **Ctrl mice** | | |
| **Body weight** | | | | | | | | | | | | | | |
| time point (day post-infection) | | | | | | | | | | | | | | |
| 0 | 100 | 10 | 10 | 10 | 10 | 10 | 10 | 10 | 10 | 10 | 10 | NI | 100 | **100,0%** |
| 1 | 100 | 10 | 10 | 10 | 10 | 10 | 10 | 10 | 10 | 9 | 10 | NI | 99 | **99,0%** |
| 2 | 100 | 10 | 10 | 8 | 10 | 10 | 10 | 10 | 10 | 9 | 10 | NI | 97 | **97,0%** |
| 3 | 100 | 10 | 10 | 8 | 10 | 10 | 10 | 10 | 10 | 9 | 10 | NI | 97 | **97,0%** |
| 6 | 100 | 10 | 10 | 8 | 10 | 10 | 10 | 10 | 10 | 9 | 10 | NI | 97 | **97,0%** |
| **Bioluminescent signal recording** | | | | | | | | | | | | | | |
| time point (hours) | | | | | | | | | | | | | | |
| 2 | 80 | 10 | 10 | 10 | 10 | 10 | 10 | 10 | 10 | NI | NI | NI | 80 | **100,0%** |
| 4 | 80 | 10 | 10 | 10 | 10 | 10 | 10 | 10 | 10 | NI | NI | NI | 80 | **100,0%** |
| 6 | 80 | 10 | 10 | 10 | 10 | 10 | 10 | 10 | 10 | NI | NI | NI | 80 | **100,0%** |
| 8 | 80 | 10 | 10 | 10 | 10 | 10 | 10 | 10 | 10 | NI | NI | NI | 80 | **100,0%** |
| 20 | 80 | 10 | 10 | 10 | 10 | 10 | 10 | 10 | 9 | NI | NI | NI | 79 | **98,8%** |
| **CFU quantification in lung homogenates** | | | | | | | | | | | | | | |
| | 100 | 9 | 9 | 9 | 9 | 9 | 9 | 9 | 9 | 9 | 10 | NI | 91 | **91,0%** |
| **PFU quantification in lung homogenates** | | | | | | | | | | | | | | |
| plaque assay | 100 | 9 | 9 | 9 | 9 | 9 | 9 | 9 | 9 | 9 | 10 | NI | 91 | **91,0%** |
| qPCR | 100 | 9 | 9 | 9 | 9 | 9 | 9 | 9 | 9 | 9 | 10 | NI | 91 | **91,0%** |
| **ELISA IgG anti-PAK_P4_CHA** | | | | | | | | | | | | | | |
| ELISA absorbance values | 105 | 10 | 10 | 10 | 10 | 10 | 10 | 10 | 10 | 10 | 10 | 5 | 105 | **100,0%** |
| ELISA-derived $EC_{50}$ | 105 | 10 | 10 | 10 | 10 | 10 | 10 | 9 | 8 | 8 | 10 | 5 | 100 | **95,2%** |
| **ELISA IgG anti-$CHA_{lumi}$ outer membrane proteins** | | | | | | | | | | | | | | |
| ELISA absorbance values | 110 / 22* | 2* | 2* | 2* | 2* | 2* | 2* | 2* | 2* | 2* | 2* | 2* | 22* | **100,0%** |
| ELISA-derived $EC_{50}$ | 110 / 22* | 2* | 2* | 2* | 2* | 2* | 2* | 2* | 2* | 2* | 2* | 2* | 22* | **100,0%** |
| **Phage neutralization assays** | | | | | | | | | | | | | | |
| Neutralization curves | 110 / 22* | 2* | 2* | 2* | 2* | 2* | 2* | 2* | 2* | 2* | 2* | 2* | 22* | **100,0%** |
| Neutralization-derived $NT_{50}$ | 110 / 22* | 2* | 2* | 2* | 2* | 2* | 2* | 2* | 2* | 2* | 2* | 2* | 22* | **100,0%** |
| **Immunofluorescence analysis** | | | | | | | | | | | | | | |
| Microscope preparations | 50 / $10^{\#}$ | $1^{\#}$ | $1^{\#}$ | $1^{\#}$ | $1^{\#}$ | $1^{\#}$ | $1^{\#}$ | $1^{\#}$ | $1^{\#}$ | $1^{\#}$ | $1^{\#}$ | NI | $10^{\#}$ | **100,0%** |

**Legend: ***pooled serum from 5 mice belonging to the same sub-group (low and high immunization dose of phage), *i.e.* 2 pooled serum samples per group; $^{\#}$pooled serum from the 5 mice belonging to the sub-group immunized with the low dose of phage only, *i.e.* 1 pooled serum sample per group; **NI**: not involved in the corresponding experiment/assay; **Ctrl mice**: healthy unmanipulated mice.

**Table S3. Data completeness with final number of animals involved in each group.**

#### Estimation of the number of phage particles that can be neutralized by the serum of a single individual (mouse or human) under conditions of high immunization

From neutralization experiments in mice, we considered the situation where we observed the highest immunization, as a worst-case scenario (groups A’ and B’, high-dose immunized animals). We hypothesized that the distribution of IgG antibodies involved in neutralization was restricted to the blood compartment. Knowing:

- the number of phage particles present in the phage suspension used for the neutralization assay (here: $2.5 \text{x} 10^4$ PFU in 30 µL),

- the volume of serum added to the phage suspension during the assay (here: 30 µL) and the resulting dilution factor (here: 2),
- the highest serum dilution factor where no PFU was detected (here: 16),
- the mean body weight of mice in our experiment (26.1 g),
- the mean total blood volume of mice (70 mL/Kg, *The laboratory mouse, Handbook of Experimental Animals, Elsevier, The Academic Press, 2004, Editor: Hans Hedrich*),
- the hematocrit of mice (45%, *The laboratory mouse, Handbook of Experimental Animals, Elsevier, The Academic Press, 2004, Editor: Hans Hedrich*),

we calculated the number of phage particles that the whole serum of one animal could neutralize as:

$[2.5 \times 10^4 \times 2 \times 16 \times (0.0261 \times 70 \times 0.55 \times 1000)] / 30 =$ **$2.6 \times 10^7$ PFU**.

We then performed the same calculation with extrapolation to the human body (total blood volume: 70 mL/Kg, mean weight: 70 Kg, Hematocrit: 45%). We obtained a total neutralizing capacity of **$2.5 \times 10^{10}$ PFU**.
